# A membrane-coupled encounter state of lipid-free apolipoprotein A-I at the ABCA1 ectodomain

**DOI:** 10.64898/2026.12.11.773229

**Authors:** Arvinpreet Kaur, Arjun Ray

**Author notes:** Corresponding author: Arjun Ray, Department of Computational Biology, Indraprastha Institute of Information Technology Delhi (IIIT-Delhi), Okhla Industrial Estate, Phase III, New Delhi 110020, India.

## Abstract

ATP-binding cassette transporter A1 (ABCA1) initiates high-density lipoprotein biogenesis by loading lipid-poor apolipoprotein A-I (ApoA1) with phospholipid and cholesterol. Biochemical studies place ApoA1 either on extracellular domain 1 (ECD1) of ABCA1 or on a separate phospholipid-rich membrane site, and current models link the two sequentially. Here we show that the acceptor can occupy both at once. In 18 coarse-grained trajectories (5 µs) of full-length human ABCA1, ATP-unbound and ATP-bound, in a seven-component bilayer reproducing the lipid composition of macrophage-derived nascent HDL, with ApoA1 introduced at three starting positions, nine ended in a ternary ABCA1–ApoA1–membrane configuration. It persisted: in the six of these that formed it during the simulation, it was retained for 90–100% of subsequent frames. In runs that switched configurations, adding membrane contact left the ApoA1–ABCA1 interaction energy unchanged, and per contacting bead pair the ABCA1 and membrane contacts were equally strong. Contact with ABCA1 exceeded a geometric chance baseline by two orders of magnitude. ApoA1 engaged eight extracellular segments: on ECD1, including the aromatic sterol-exit pocket (F466, Y482) and the epitope-tolerant segment 202–217, when it started at the ECD or ABCA1 was ATP-unbound, and on ECD2 (1434–1447) in ATP-bound runs starting at the membrane. The interface pairs a hydrophobic–polar core with distributed charge complementarity and shows no excess of sequence conservation or pathogenic variation, identifying an encounter surface rather than a high-affinity motif. These simulations define a membrane-coupled encounter state that reconciles the direct-binding and membrane-remodelling models and nominate residues for mutational and atomistic tests.

## 1. Introduction

Reverse cholesterol transport returns excess cholesterol from peripheral cells to the liver on high-density lipoprotein (HDL) particles (1–4). In macrophages, ABCA1 and ABCG1, but not scavenger receptor BI, drive this pathway in vivo (5, 6). ABCA1 acts first: it effluxes phospholipid and cholesterol together onto lipid-free or lipid-poor apolipoprotein A-I (ApoA1) to form nascent HDL (3, 7, 8), and loss-of-function mutations cause Tangier disease (9, 10). Because raising HDL cholesterol has not reduced cardiovascular events, whereas cholesterol efflux capacity predicts risk independently of HDL cholesterol (11–13), the clinically relevant quantity is the efficiency with which ABCA1 hands lipid to ApoA1. That efficiency is set by a molecular encounter between two macromolecules and a membrane that has never been observed directly.

ABCA1 is a 2,261-residue member of the ABCA subfamily (14) with two transmembrane domains (TMD1, TMD2), two nucleotide-binding domains (NBD1, NBD2), two regulatory domains and two large extracellular domains (ECD1, ECD2), found only in the ABCA subfamily, that enclose an elongated hydrophobic tunnel (15). Cryo-EM structures capture the ATP-unbound state (PDB 5XJY (15)) and the ATP/Mg²⁺-bound state (PDB 7TBW (16)). On ATP binding the NBDs close and the ECDs rotate, and a sterol-like density appears in an aromatic pocket near the top of the ECD tunnel, from which cholesterol has been proposed to leave towards acceptors such as ApoA1 (16). A charged ECD1 gateway (residues 564–592) has been proposed to pass outer-leaflet phospholipid into the tunnel (17). Coarse-grained and atomistic simulations have described lipid extraction through this gateway (17), and lipid-stabilising contacts in a heterogeneous membrane (18); cryo-EM in nanodiscs has shown ABCA1-induced membrane curvature (19), and our companion study characterised the state-dependent lipid environment of ABCA1 alone (20, 21). None of these structures or simulations contains the acceptor, and the interaction between such transporters and acceptors such as ApoA1 is still listed as an open question (16).

ApoA1 is an amphipathic, largely α-helical protein whose conformation depends on its lipid environment (3, 22). The monomeric lipid-free form, the species on which ABCA1 acts, resists crystallisation; an atomistic model of the full-length monomer, consistent with published EPR data and supported by ITC and CD experiments, describes a compact form that opens in a stagewise manner in the presence of cholesterol (23). Opening of the N-terminal helix bundle, held closed by aromatic and cation–π contacts and hinged at residues 37–41, is proposed to precede lipid binding, and ApoA1 binds purified ABCA1 directly (24). Helix 10 in the C-terminal region promotes ABCA1-dependent efflux (25, 26).

Two classes of model explain how ApoA1 is recruited. In direct-interaction models ApoA1 binds the extracellular domains of ABCA1: mutations in the large extracellular loops disrupt crosslinking to ApoA1 (27), crosslinking assigns the interaction to ECD1 (28), and binding requires ATP hydrolysis and a conformational change of the ECD (29). In membrane-remodelling models ABCA1 reorganises the surrounding bilayer, and ApoA1 acquires lipid from a separate, high-capacity, phospholipid-rich membrane site that requires functional ABCA1 but is not on the transporter (30, 31); ApoA1 also binds PI(4,5)P₂, which ABCA1 translocates to the outer leaflet (32). The models that connect these observations are sequential, with ApoA1 binding either the transporter or the membrane at a given time. A configuration in which ApoA1 contacts the transporter and the bilayer simultaneously, which would place the acceptor directly at the site of lipid export, is not part of these models and has not been tested.

The earlier coarse-grained simulations of lipid extraction by ABCA1 used a pure POPC bilayer, and their authors noted that such a bilayer is only a first approximation to the plasma membrane and that complex lipid mixtures should be used in future work (17). Here we present, to our knowledge, the first molecular simulations of full-length human ABCA1 together with monomeric ApoA1 in a multicomponent membrane. We simulated both nucleotide states from experimental cryo-EM coordinates in a seven-component bilayer whose composition reproduces that of the 12 nm nascent HDL particles that ABCA1 generates from macrophages (33), with ApoA1 introduced at three starting positions (18 trajectories of 5 µs, Martini 2.2). Because the outcome of an association simulation can reflect where the partner was placed, we measured the starting geometry of every trajectory, classified every frame by minimum-distance contacts, normalised lipid enrichment against a protein-free control with the same shell geometry, and compared contacts residue by residue with published mutagenesis, crosslinking, cryo-EM and human variant data. We show that ApoA1 forms a persistent ternary configuration with ABCA1 and the bilayer, map the ECD segments and ApoA1 surfaces it uses, and identify a phosphatidylinositol-rich lipid environment shared by both proteins. We use “encounter state” for an association that persists for microseconds without the sequence constraint of a specific binding site.

## 2. Materials and Methods

### 2.1 Systems and numbering

Full-length human ABCA1 was simulated in ATP-unbound and ATP-bound states with one monomeric ApoA1 (243 residues, mature numbering; mature = precursor − 24) in a bilayer of POPC 36%, POSM 12%, POPE 12%, POPI 10%, POPS 8%, LPC 5% and cholesterol 17% in both leaflets. This composition reproduces the lipid stoichiometry of the 12 nm nascent HDL particle that ABCA1 generates from J774 macrophages and ApoA1: a free cholesterol to phospholipid molar ratio of 39:195, equivalent to 17 mol% cholesterol, and a phospholipid distribution of PC 43%, SM 15%, PE 14%, PI 12%, PS 10% and lyso-PC 6% (33). Plasma-membrane microparticles shed by the same cells have the same phospholipid distribution, which the authors consider to originate from plasma-membrane raft domains (33), so the bilayer approximates the lipid pool on which ABCA1 acts rather than the bulk plasma membrane. Each class is represented by one palmitoyl-oleoyl species, the data come from a mouse macrophage line, and the composition is applied to both leaflets. All six systems were built with INSANE (34) in a 50 × 50 × 25 nm box with 8,316–8,357 lipids (4,137–4,182 per leaflet), 410,694–413,067 water beads and 1,525–1,534 Na⁺ counter-ions that neutralise the charge of lipids and proteins, without added salt, giving 510,760–513,417 beads per system. The simulated chains keep the non-native terminal residues of the deposited constructs (21 N-terminal and 23 C-terminal residues in ATP-unbound, 9 C-terminal residues in ATP-bound), which have no canonical number and lie at the cytosolic termini; ATP-unbound coordinates are therefore offset (canonical = raw − 21), whereas ATP-bound coordinates use canonical numbering. ABCA1 input structures were the final (10 µs) frames of replicate 1 of a companion study of ABCA1 alone (20) (S1; see Section 2.2 for S2 and S3), built from PDB 5XJY (ATP-unbound (15)) and 7TBW (ATP/Mg²⁺-bound (16)) with state-specific elastic networks. The 7TBW structure was determined with the hydrolysis-deficient mutant E1058Q/E2070Q (16); the simulated chains carry the wild-type Glu1058 and Glu2070, so the ATP-bound model represents a pre-hydrolysis conformation. Residues without deposited coordinates were present in both all-atom input models: the ATP-unbound model, including the 360 canonical residues absent from 5XJY, was the final frame of a 1 µs atomistic simulation of ABCA1 in a bilayer (18), and 333 canonical residues of the ATP-bound model were built with MODELLER. In that study each state was simulated in five 10 µs replicas in the same seven-component bilayer (Martini 2.2 protein force field with martinize2; elastic network of 500 kJ mol⁻¹ nm⁻² between 0.5 and 0.9 nm built separately from each structure; residues missing from 7TBW modelled with MODELLER), together with a 10 µs protein-free bilayer of the same composition; the topologies, run inputs and final frames of its replicas are deposited at Zenodo (21). Domains follow Qian et al. (15): ECD1 46–629, ECD2 1366–1639, TMD1 1–45 and 630–902, TMD2 1327–1365 and 1640–1906, NBD1 903–1147, NBD2 1907–2143, R1 1182–1251 and R2 2155–2220; the linkers 1148–1181, 1252–1326, 2144–2154 and 2221–2261 belong to none of these domains. ApoA1 helices H1–H10 follow residues 7–45, 51–63, 65–95, 100–119, 123–131, 135–140, 142–182, 198–201, 203–217 and 224–240. ApoA1 residues are numbered as in Ray et al. (23) (mature protein, 1–243); the angle between its N- and C-terminal domains is defined by residues R171, K182 and L214, and for display the N-terminal domain is drawn as residues 1–184 and the C-terminal domain as 185–243.

### 2.2 ApoA1 model and system construction

ApoA1 was taken from the full-length monomeric lipid-free model of Ray et al. (23) in its closed conformation (a frame at 5.1 µs of an atomistic trajectory) and, like ABCA1, converted to Martini 2.2 with martinize2 (vermouth 0.9.6 (35)), with secondary structure assigned by DSSP, neutral histidines, and an elastic network on the backbone beads (force constant 500 kJ mol^-1^ nm^-2^ between 0.5 and 0.9 nm). All 18 trajectories started from this structure. For each ABCA1 state, ApoA1 was introduced by three protocols: near the extracellular domains (S1), at an intermediate position between the domains and the membrane (S2), and near the membrane surface (S3). In S1 ApoA1 was placed beside ECD1 in the initial build. For S2 and S3 the ABCA1 coordinates are the final (5 µs) frame of replicate 1 of S1 in the same nucleotide state (identical in S2 and S3; backbone RMSD to that frame 0.0 Å), ApoA1 was re-placed at a different position relative to the transporter in each system, and a new bilayer, solvent and counter-ions were built around each protein pair with INSANE, so that the lipid positions are independent in all six systems (the three replicates of one system share them). These names describe the intended placement. In the built systems, before energy minimisation, the closest distances from ApoA1 to ABCA1 and to the membrane (extracellular PO4 beads) were, for ATP-unbound and ATP-bound respectively, 6.5 and 6.0 Å to ABCA1 and 42.5 and 36.6 Å to the membrane in S1, 10.7 and 12.3 Å to ABCA1 and 30.1 and 10.9 Å to the membrane in S2, and 12.7 and 15.2 Å to ABCA1 and 6.2 and 3.1 Å to the membrane in S3. Minimisation and equilibration changed these distances, so we also report where each system stood when the production simulations started (Table 1): S1 starts with ApoA1 4.3–4.4 Å from ECD1; S2 starts free (9.1 Å from ABCA1, 27.8 Å from the membrane) for ATP-unbound but already touching both partners (4.7 Å and 5.2 Å) for ATP-bound; S3 starts at the membrane (4.6–4.7 Å) with 11.2 Å (ATP-unbound) or 7.1 Å (ATP-bound) to ABCA1. S2 therefore supports no comparison between nucleotide states. Each system was simulated in both ABCA1 states with three replicate trajectories; a system and state is written, for example, S1 ATP-unbound.

**Table 1.** Inventory of the 18 trajectories. Start is the measured class of the first frame (Fig. 1a); percentages are of frames in 0.5–5 µs; the last two columns give, for the nine runs that end ternary, the first frame at which ApoA1 touched ABCA1 and the membrane together and the share of the following frames that stayed ternary (a dash marks a run that did not end ternary). The share is counted from the first ternary frame to 5 µs, so it can differ from the ternary share of 0.5–5 µs. Start distances, and the brief ternary visits of runs that did not end ternary (S1 ATP-bound run 1, S2 ATP-unbound run 1 and S3 ATP-unbound run 1), are in the supplemental Excel file.

| **Run** | **Start** | **Mode at 5 µs** | **Direct %** | **Ternary %** | **Membrane only %** | **Free %** | **First ternary (µs)** | **Ternary retained %** |
|---|---|---|---|---|---|---|---|---|
| S1 ATP-unbound r1 | ECD start | Direct | 100.0 | 0.0 | 0.0 | 0.0 | - | - |
| S1 ATP-unbound r2 | ECD start | Direct | 100.0 | 0.0 | 0.0 | 0.0 | - | - |
| S1 ATP-unbound r3 | ECD start | Direct | 100.0 | 0.0 | 0.0 | 0.0 | - | - |
| S1 ATP-bound r1 | ECD start | Direct | 100.0 | 0.0 | 0.0 | 0.0 | - | - |
| S1 ATP-bound r2 | ECD start | Direct | 100.0 | 0.0 | 0.0 | 0.0 | - | - |
| S1 ATP-bound r3 | ECD start | Direct | 100.0 | 0.0 | 0.0 | 0.0 | - | - |
| S2 ATP-unbound r1 | Free start | Direct | 99.5 | 0.5 | 0.0 | 0.0 | - | - |
| S2 ATP-unbound r2 | Free start | Direct | 100.0 | 0.0 | 0.0 | 0.0 | - | - |
| S2 ATP-unbound r3 | Free start | Ternary | 0.0 | 100.0 | 0.0 | 0.0 | 0.27 | 97.5 |
| S2 ATP-bound r1 | Ternary start | Ternary | 15.5 | 84.5 | 0.0 | 0.0 | 0.00 | 76.5 |
| S2 ATP-bound r2 | Ternary start | Ternary | 0.0 | 100.0 | 0.0 | 0.0 | 0.00 | 97.4 |
| S2 ATP-bound r3 | Ternary start | Ternary | 68.0 | 32.0 | 0.0 | 0.0 | 0.00 | 30.0 |
| S3 ATP-unbound r1 | Membrane start | Membrane only | 0.0 | 0.0 | 100.0 | 0.0 | - | - |
| S3 ATP-unbound r2 | Membrane start | Ternary | 0.0 | 100.0 | 0.0 | 0.0 | 0.02 | 99.2 |
| S3 ATP-unbound r3 | Membrane start | Ternary | 0.0 | 100.0 | 0.0 | 0.0 | 0.30 | 99.7 |
| S3 ATP-bound r1 | Membrane start | Ternary | 0.0 | 100.0 | 0.0 | 0.0 | 0.00 | 100.0 |
| S3 ATP-bound r2 | Membrane start | Ternary | 0.0 | 98.6 | 1.4 | 0.0 | 0.00 | 90.2 |
| S3 ATP-bound r3 | Membrane start | Ternary | 0.0 | 100.0 | 0.0 | 0.0 | 0.00 | 99.6 |

### 2.3 Simulation protocol

Systems were minimised and equilibrated before production runs with the Martini 2.2 protein and Martini 2.0 lipid and ion parameters (36, 37): two steepest-descent minimisations (5,000 and 25,000 steps, flexible water), then five equilibration steps without position restraints (time steps 2, 5, 10, 15 and 20 fs; 1.0, 1.0, 1.0, 0.75 and 1.0 ns, 4.75 ns in all) at 303.15 K and 1 bar with the velocity-rescaling thermostat and semi-isotropic Berendsen pressure coupling. Production used GROMACS 2022.3 with a 20 fs time step (leap-frog), the velocity-rescaling thermostat at 303.15 K (τT = 1 ps; protein, lipid and solvent groups (38)), semi-isotropic Parrinello–Rahman pressure coupling at 1 bar (τP = 12 ps, compressibility 3 × 10⁻⁴ bar⁻¹), the Verlet cut-off scheme (neighbour list every 20 steps), 1.1 nm potential-shifted cut-offs for van der Waals interactions and reaction-field electrostatics (εr = 15, εrf = ∞), and LINCS constraints, as read from the run logs. Boxes measured about 47.3 × 47.3 × 26.2 nm³ at the end of the runs. Coordinates were written every 100 ps and analysed at a 1 ns stride (5,001 frames per trajectory). Three trajectories per state and start were run from the same coordinates with independent random seeds, giving 18 trajectories of 5 µs (90 µs in all; 81 µs analysed). The analysis window is 0.5–5 µs. The reasons for choosing Martini 2.2 are given in Section 4.5.

### 2.4 Contact classification

A frame was assigned to one of four configurations from two contacts of ApoA1, each with a 6 Å threshold: with ABCA1 (any bead pair) and with the membrane (any ApoA1 bead and a phosphate bead, PO4, of the extracellular leaflet, the leaflet being fixed from the first frame). The configurations are Direct (ABCA1 only), Membrane only, Ternary (both) and Free (neither), and distances of ApoA1 to the membrane are quoted to the same phosphate beads. The phosphate rule requires ApoA1 to reach the level of the headgroups. Counting any lipid bead instead, including the headgroup beads above the phosphates and cholesterol, gives the same configuration at 5 µs in all 18 runs; the time fractions change in three runs (ternary: S2 ATP-unbound run 1, 0.5 to 3.8%; S2 ATP-bound run 1, 84.5 to 86.2%; S2 ATP-bound run 3, 32.0 to 45.3%), and the first ternary frame of S2 ATP-unbound run 3 moves from 0.27 to 0.01 µs. Cutoff sensitivity (5.5–10 Å), equilibration cuts (0, 0.5, 1 µs) and split-half agreement of hotspots were checked (Sections 3.2 and 3.5). Ternary persistence is the fraction of frames in the ternary configuration after its first occurrence. Pooled fractions are the means of the per-run fractions in a nucleotide state; their 95% intervals are percentile intervals from 10,000 bootstrap resamples of the nine runs of that state (NumPy default_rng, seed 20261202), and intervals for run counts are exact binomial (Clopper–Pearson). With nine runs per state and different starts these intervals describe the spread between runs, not sampling error of one design.

### 2.5 Residue contacts and hotspots

Per-residue contact occupancy is the fraction of frames in which any bead of the residue lies within 6 Å of the partner. A residue pair is in contact in a trajectory if the occupancy is ≥0.30; a hotspot segment is a residue stretch with occupancy ≥0.30 in at least two of the three trajectories of a system in one state. Systems and states were not pooled, except in the consensus count. Domain footprints count residues with occupancy ≥0.30 per trajectory. Overlap between systems and states is the Jaccard index of the ECD residues with occupancy ≥0.30 in at least one replicate. In the block-permutation null, the contiguous blocks of one set (gaps of up to three residues joined) were moved independently to random positions within the same ECD (4,000 draws, NumPy RandomState, seed 7; one-sided), with Benjamini–Hochberg correction across the overlap tests. For ApoA1, per-residue contact with ABCA1 and with membrane lipid was computed every 10 ns within ternary frames of the nine ternary runs. The consensus count is the number of runs in which an ABCA1 residue had occupancy ≥0.30, computed from the trajectories at 1 ns stride over 0.5–5 µs (4,501 frames), over all 18 runs and over the nine ternary runs, with every run weighted equally.

### 2.6 Literature, conservation and variant annotation of contact residues

Residue-level calls were assembled from the literature as loss of function or tolerated (25 and 37 ABCA1 ECD residues; 2 and 16 ApoA1 residues). A residue was called loss of function when activity was abolished, markedly reduced or at most 58% of wild type, tolerated when it was unchanged, increased or at least 80% of wild type, and intermediate between these; reductions reported without a value were left unresolved.

Intermediate and unresolved residues are shown separately and do not enter the comparison of loss-of-function with tolerated residues. Each residue is placed at its peak occupancy (mean of three replicates, maximum over the six combinations of system and state). Pathogenic and likely pathogenic variants (ACMG class 4–5) in the Teigen et al. variant set (39, 40) were checked against the hotspot segments. Comparisons between classes are descriptive: residues are not independent and were not selected to cover the interface. Each residue was also annotated from public sets (ClinVar, gnomAD v4.1.2 and UniProt records retrieved on 12 October 2026, IntAct records on 14 October 2026): evolutionary conservation as the ConSurf grade (1, variable, to 9, conserved) computed on the ATP-unbound (5XJY) and ATP-bound (7TBW) models for ABCA1 and on the ApoA1 model for ApoA1, with grade ≥ 8 called conserved (for ABCA1, the mean of the two models; ConSurf runs of October 2026 with default settings, homologues from UniRef90 at 35–95% identity to the query, 150 sequences in each final alignment including the query, and Bayesian estimation of position-specific rates; for ApoA1 the homologue search was jackhmmer 3.3.2, one iteration, E ≤ 10⁻⁴); ClinVar missense variants (Pathogenic and Likely pathogenic, P/LP; uncertain significance, VUS; benign) on the canonical transcripts (ABCA1 NM_005502.4 / O95477; ApoA1 NM_000039.3 / P02647, mature = precursor − 24); and gnomAD missense variants on the canonical transcripts with their allele frequencies and REVEL scores. For the eight ABCA1 hotspot segments and for the ApoA1 residues in contact with ABCA1 (occupancy ≥ 0.30 in at least two of three trajectories of any system and state; 76 residues) we compared the mean ConSurf grade, the fraction of conserved residues, the number of residues with a ClinVar P/LP variant and the fraction of residues with a gnomAD missense variant against 5,000 null draws (NumPy RandomState, seed 11): random placement of segments of the same lengths within ECD1 and ECD2 for ABCA1, and circular shifts of the contact pattern along the sequence for ApoA1 (two-sided, with the +1 correction). For lipid-contacting residues, UniProt O95477 features (transmembrane limits, lipidation, glycosylation, natural variants, mutagenesis) and the IntAct record of the ABCA1–ApoA1 interaction (mutations that disrupt or strengthen binding) were taken from the UniProt and IntAct records, and sets of residues were compared with the remaining residues by Fisher’s exact test, descriptively.

### 2.7 Cavity volume, B-factors, principal-component analysis and structure comparison

The volume of the inner cavity was computed with CICLOP (41) in coarse-grained mode (-vol_profile, 3 Å slices) on whole (unwrapped) ABCA1 with all water beads and without ApoA1, in 46 frames per run (every 100 ns from 0.5 to 5 µs), with the backbone beads as the fit group, following the companion ABCA1-only study. CICLOP rotates the principal axis of the protein onto z; the sign of the axis was kept in every frame so that it pointed from the NBDs to the ECDs, which gives both states the same orientation. Slice volumes were assigned to heights h from the centre of the 12 transmembrane helices (positive towards the ECDs), summed in 6 Å bins and in four height ranges (below −18, −18 to 18, 18 to 60 and above 60 Å), and averaged over the frames of each run; their sum is the total profile volume. CICLOP returned no cavity in 11 of the 828 frames, which were left out. The total voxel count that CICLOP also reports was averaged in the same way as a check. Backbone B-factors were computed with gmx rmsf -oq (fit and analysis on the backbone beads, 901 frames at 5 ns spacing from 0.5 to 5 µs), and principal components of the backbone motion with gmx covar (fit on the TMD and NBD backbone beads, non-mass-weighted; analysis on all backbone beads) for each run separately. The first eigenvector was written as an NMD file and drawn as a porcupine plot. All backbone beads were included in both analysis groups. Index files were written with at most 12 numbers per line, because GROMACS truncates numbers at the end of very long index lines. B-factors and eigenvectors are per run.

Cavity volumes were computed per run and are summarised as mean ± SD of the nine runs of a state, without a significance test because the start conditions differ between systems. The hotspot segments were compared across deposited structures: 5XJY and 7TBW (the simulation inputs) and the nucleotide-free 7TC0 (digitonin, 3.1 Å) and 7TBY (nanodisc, 4.0 Å) (16). Residues without coordinates were counted, and for 7TC0 and 7TBY the Cα RMSD of each segment from 5XJY was measured after superposing all residues of the same ECD resolved in both structures (Biopython).

### 2.8 Lipid analyses

Two measures were used. First, the ProLint-style contact index: per-protein lipid number weighted by the number of protein residues contacted, expressed as share of contacted lipid divided by the bulk fraction (1 = bulk), reported per trajectory; effects were tested with a system-stratified exact permutation test over bound and unbound runs with Benjamini–Hochberg correction. Second, a direct count in the ten runs in which ApoA1 touches the bilayer: every extracellular-leaflet lipid with any bead within 6 Å of ApoA1 or of ABCA1 was counted once per frame (every 20 ns, 0.5–5 µs) and assigned to lipids touching ApoA1 only, ABCA1 only or both. Leaflets were assigned lipid by lipid from the orientation of the PO4 bead relative to the tail beads, with the extracellular side defined by the ECD, and cholesterol took the leaflet of its nearest phospholipid; a single z cut-off per frame gave a different label for 7–14% of lipids in these undulating bilayers and was not used, and the orientation rule gave half of every lipid species to each leaflet. Enrichment is the class share divided by the bulk fraction. Because the any-bead 6 Å shell rule is biased against small molecules such as cholesterol, raw shell enrichment was divided by a protein-free null: copies of the final-frame bead cloud of ApoA1 and of the ABCA1 belt, in their ternary arrangement from S2 ATP-unbound run 3 and S2 ATP-bound run 2, were placed at random positions and rotations on the extracellular leaflet of the 10 µs protein-free control bilayer of the companion study (20) (the same seven lipid species and proportions, 8,448 lipids, 47.3 × 47.3 × 7.7 nm³; 101 frames, 16 placements per frame and template; NumPy RandomState, seed 11), and the same shell rule was applied. The null is 1.3–1.4 (POPI) and 0.3–0.5 (cholesterol) for lipids touching only ApoA1, 1.0 and 0.9 for lipids touching only ABCA1, and 1.4–1.6 and 0.15–0.24 for lipids touching both. The ABCA1 belt, used for the null, the maps and the radial profile, is the set of ABCA1 beads within 30 Å of the mean height of the extracellular leaflet. Local composition maps were built in the frame of ABCA1 (optimal in-plane fit of the transmembrane beads of the belt) or of ApoA1 (centre and long axis, frames with membrane contact) as the local share of each lipid divided by its bulk fraction in 2 nm bins; the radial profile uses the minimum distance to protein beads. ABCA1 architecture was measured per frame as the distance between the backbone beads of G936 and S2046 (NBD pair 1), the angle between the principal axes of the backbone beads of TM1–6 and TM7–12 (TMD angle; helix limits TM1 22–45, TM2 630–663, TM3 678–705, TM4 716–741, TM5 747–768, TM6 821–845, TM7 1349–1365, TM8 1640–1678, TM9 1696–1721, TM10 1737–1756, TM11 1765–1786, TM12 1850–1873), and the angle between the membrane normal (from the intracellular to the extracellular leaflet centroid) and the principal axis of all ECD1 and ECD2 beads (ECD tilt); principal axes are unweighted. The TMD angle depends on how the domain axis is defined: using only the TM5–TM6 and TM11–TM12 helices, the companion study obtained the reverse ordering (37° ATP-unbound against 30° ATP-bound) (20). A cholesterol was counted as intracavity in a frame when its bead centroid was within 8 Å of a TMD1 and of a TMD2 backbone bead and between 25 Å below and 15 Å above the mean height of the TMD backbone beads (geometric only, not evidence of transport). Quality-control metrics were computed every 20 ns.

### 2.9 Charge complementarity and residue-type analyses

Martini has no hydrogen bonds, so interaction types were described with coarse-grained proxies. Charged side-chain beads were Lys and Arg SC2 (positive) and Asp and Glu SC1 (negative). In the frames of the 0.5–5 µs window in which ApoA1 touched ABCA1 (direct or ternary mode; every fifth frame, up to 901 frames per run), minimum-image distances between ABCA1 and ApoA1 charged beads were computed and pairs within 6 Å (the contact cut-off) were counted as salt-bridge-like, separately for opposite and like signs. For each frame the fraction of charged-bead contacts that were opposite in sign was compared with the fraction expected from the numbers of positive and negative charged beads of each protein within 12 Å of the other (the charge composition of the interface); runs were the units, and the sign of the excess was tested across runs. Pair occupancy was the share of contact frames in which a pair was within 6 Å, and a pair was called persistent at ≥0.30 in at least two of the three runs of a system in one state. For lipid-contacting residues, the residue types (basic K/R, acidic D/E, polar S/T/N/Q/H, aromatic F/W/Y, aliphatic A/V/I/L/M, and G/P/C) of the lipid-preferential transmembrane residues were compared with those of the other transmembrane residues by Fisher’s exact test with a Bonferroni correction over the six classes. All comparisons are descriptive.

### 2.10 Chance contact, contact kinetics and pose

Chance contact. In 91 frames per run (every 50 ns, 0.5–5 µs), ApoA1 was treated as a rigid body and re-placed 1,000 times (NumPy default_rng, seed 20261201) at a uniformly random lateral position in the periodic box and a random rotation about the membrane normal, keeping its height and tilt; ABCA1 and lipids were left as they were in that frame. Placements with any ApoA1–ABCA1 bead pair closer than 4.0 Å were rejected as sterically impossible (about 5% of placements), and the fraction of the remainder with a bead pair within 6 Å is the chance probability of contact. The baseline does not model diffusion or overlap with lipids. Contact kinetics. ApoA1–ABCA1 residue contacts (6 Å) were evaluated with MDAnalysis (42) every nanosecond. For each hotspot segment the occupancy, the lengths of uninterrupted contact bouts (also with gaps of up to 5 ns closed) and, for the whole interface, the Jaccard index of the sets of contacting ABCA1 residues in frames 1, 10, 100 and 1000 ns apart were computed. Pose. ApoA1 backbone coordinates after superposition of the ABCA1 ectodomain backbone (residues 46–629 and 1366–1639) on a reference of the same nucleotide state (frame at 0.5 µs of S1 replicate 1) were sampled every 50 ns; the pose RMSD between two frames is the RMSD of the ApoA1 backbone coordinates without further fitting, and the value for two runs is the mean over all pairs of their sampled frames.

### 2.11 Interaction energies

Interaction energies of ApoA1 with ABCA1 (split into the eight hotspot segments and the remainder) and with each lipid species were obtained by rerunning GROMACS 2021.1 (gmx mdrun -rerun) on the protein–lipid trajectory thinned to 5 ns (901 frames, 0.5–5 µs) with the production parameters (1.1 nm potential-shifted cut-offs, reaction field with εr = 15) and one energy group for each of these sets. Water and ions were removed, which leaves pairwise protein–protein and protein–lipid terms unchanged; in the ATP-bound systems ATP and the two Mg²⁺ ions, which are absent from the protein–lipid files, were removed from the topology. The short-range Lennard-Jones and Coulomb terms are reported in kJ mol⁻¹ per frame. In the same frames the ApoA1–ABCA1 and ApoA1–lipid bead pairs within 6 Å (the contact criterion) and within 11 Å (the non-bonded cut-off) were counted, so that energies can be expressed per bead pair. For the energies and bead pairs, ABCA1 contact is as in Section 2.4 and lipid contact means ApoA1 within 6 Å of any lipid bead, matching the pairs that enter the lipid energy; direct, ternary and membrane-only frames in this analysis follow these two contacts at 5 ns spacing, and the unit of analysis is the run. These are interaction energies of the coarse-grained force field, not binding free energies.

### 2.12 Statistical analyses

The unit of analysis is the trajectory; frames within a run are correlated and are not treated as replicates. There are three replicates per system and state, and the starts differ between systems, so comparisons are descriptive. Intervals over runs are bootstrap percentile intervals and intervals for run counts are exact binomial (Section 2.4). Overlap of contacted residues was tested against a block-permutation null (Section 2.5) and nucleotide-state effects on the lipid contact index with a system-stratified exact permutation test (Section 2.8), both with Benjamini–Hochberg correction. Conservation and variation at contact residues were compared with 5,000 random draws, two-sided (Section 2.6). Counts of residue classes were compared with Fisher’s exact test, with a Bonferroni correction over the six residue types (Section 2.9), and peak occupancies of loss-of-function and tolerated residues with the Mann–Whitney test.

### 2.13 Software and availability

Analyses used MDAnalysis (42), NumPy and SciPy; renders used VMD 1.9 with Tachyon (analysis: MDAnalysis 1.1.1, NumPy 1.19.5, SciPy 1.5.3, GROMACS 2022.3). The energy reruns used GROMACS 2021.1. System inputs, processed tables, analysis code and the ApoA1 model are deposited in a Zenodo repository (https://doi.org/10.5281/zenodo.25084405).

## 3. Results

### 3.1 ABCA1 and ApoA1 remain stable, and ABCA1 retains the architecture of its nucleotide state

All six systems (one ABCA1, one ApoA1, 8,316–8,357 lipids, water and counter-ions in a 50 × 50 × 25 nm box; supplemental Fig. S1a–f, supplemental Table S1) were stable over 5 µs. The ApoA1 backbone RMSD remained near 1.7 Å, as expected under its elastic network, and the ABCA1 RMSD averaged 4.6 Å (per-run means 3.5–7.1 Å) in ATP-unbound and 3.9 Å (2.6–4.7 Å) in ATP-bound runs, with one S2 ATP-unbound run drifting to 7–9 Å (supplemental Fig. S2a–d). ApoA1 did not interact with ABCA1 through the periodic boundary: in frames sampled every 10 ns from 0.5 to 5 µs, it never came closer than 13.9 Å (minimum-image distance) to any cytoplasmic domain or linker, beyond the 11 Å non-bonded cut-off. Area per lipid (0.54 nm²) and bilayer thickness (4.03 nm) were constant across runs (supplemental Fig. S2e,f). Backbone flexibility concentrated at the ECD tips and the cytosolic ends, and the first principal component (25–80% of the variance, median 51%) was dominated by ECD displacement in both states (supplemental Fig. S3a,b). The two states kept distinct architectures in every system: NBD pair-1 separation of about 20 Å against 7 Å, a TMD1–TMD2 angle of 40–50° against 61–63°, and an ECD tilt of 30–37° against 65–78° (ATP-unbound against ATP-bound; supplemental Fig. S4a–d). The inner cavity was slightly smaller with ATP bound: the CICLOP profile volume was 30.7 ± 0.3 × 10³ Å³ against 32.9 ± 1.0 × 10³ Å³ in ATP-unbound runs (mean ± SD of nine runs per state), lower in every ATP-bound run than in any ATP-unbound run, and the voxel count gave the same direction (99.1 against 110.3 × 10³ Å³). The difference depended on height. ATP-bound ABCA1 had 29% less volume on the cytosolic side (more than 18 Å below the transmembrane centre; 11.9 against 16.8 × 10³ Å³) and 72% more at heights above 60 Å (5.5 against 3.2 × 10³ Å³), whereas the membrane span (±18 Å; 5.2 against 5.1 × 10³ Å³) and the 18–60 Å range (8.0 against 7.8 × 10³ Å³) were similar (supplemental Fig. S4e). The smaller total, the smaller cytosolic side and the larger volume far from the membrane follow the companion study of ABCA1 alone, but the smaller mid-membrane volume reported there for the ATP-bound state was not seen here (20). Because each ABCA1 model is restrained to its cryo-EM structure, these measures are not independent evidence for either structure. No elastic bond links TMD1 and TMD2, and in the ATP-unbound systems the distance between their centres decreased during equilibration, from 34.3 to 28.5 Å in S1 and from 29.5 to 24.7 and 25.7 Å in S2 and S3, which were built from a later frame of S1 (Section 2.2); in the ATP-bound systems it stayed at 24–25 Å. The transmembrane region of the ATP-unbound runs therefore should not be read as the starting conformation; this probably explains why the mid-membrane cavity difference seen in ABCA1 alone is absent.

### 3.2 Monomeric ApoA1 contacts ABCA1 and the bilayer simultaneously in half of the trajectories

We classified every frame by whether ApoA1 was within 6 Å of ABCA1 and of the phosphate beads of the extracellular leaflet (Section 2.4), as direct (ABCA1 only), membrane-only, ternary (both) or free (neither) (Fig. 1a,b). The measured starting geometries differed from the nominal build positions (Fig. 1a; Table 1): S1 started with ApoA1 on ECD1 (4.3–4.4 Å) in both states, S3 at the membrane (4.6–4.7 Å) in both states, and S2 free in the ATP-unbound state (9.1 Å from ABCA1, 27.8 Å from the membrane) but already ternary in the ATP-bound state. S1 and S3 are therefore matched between nucleotide states and S2 is not.

**Figure 1.**
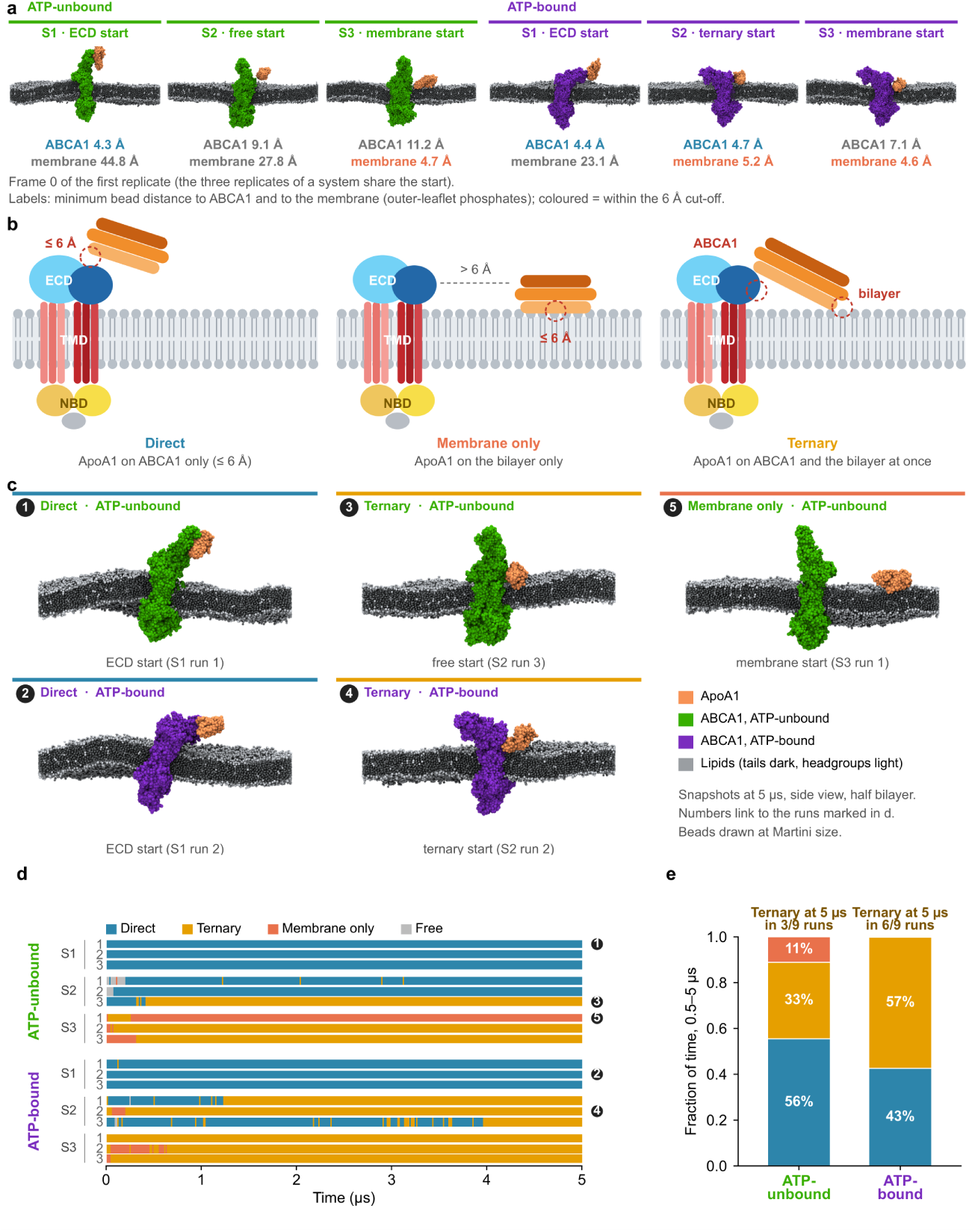
Starting geometry and binding modes. (a) The six systems and states at frame 0 of the first replicate (the three replicates share the start): S1, ECD start; S2, free start (ATP-unbound) or already ternary (ATP-bound); S3, membrane start. Minimum bead distances of ApoA1 to ABCA1 and to the extracellular phosphate beads are given below each; coloured, within the 6 Å contact cut-off. ApoA1 orange, ABCA1 green (ATP-unbound) or purple (ATP-bound), lipids grey. (b) Schematic of the three configurations. (c) Final frames (5 µs) of five runs, one per configuration and nucleotide state, chosen to illustrate each; half of the bilayer is shown, ApoA1 is on the right, and beads are drawn at Martini size. Numbers link to the runs in d. (d) Configuration in every frame of all 18 trajectories (1 ns sampling). (e) Fraction of time in each configuration (Direct, Ternary, Membrane only) over 0.5–5 µs, averaged over the runs of a nucleotide state: ATP-unbound 56% direct (95% bootstrap interval over runs 22–89%), 33% ternary (0–67%) and 11% membrane only (0–33%); ATP-bound 43% direct (13–74%) and 57% ternary (26–87%). The systems start differently, so d and e are not an ATP-state comparison.

By 5 µs, nine of the 18 trajectories had ApoA1 on ABCA1 and the bilayer together (3 of 9 ATP-unbound, 6 of 9 ATP-bound), eight on ABCA1 only and one on the bilayer only (Fig. 1c,d; supplemental Movies S1, S2). All six S1 runs were direct from 0.5 to 5 µs. In S2, one of three ATP-unbound runs reached the ternary configuration from the free start and two remained direct, while the three ATP-bound runs started and ended ternary. In S3, two ATP-unbound and all three ATP-bound runs became ternary, and one ATP-unbound run was on the bilayer alone from 0.5 µs. The exact 95% interval for nine ternary runs of 18 is 26–74%; the time spent in each configuration is given per state, with intervals over runs, in Fig. 1e and per run in Table 1. These outcomes were insensitive to the analysis choices: the run classification was identical at every contact cut-off from 5.5 to 10 Å, and the ternary fraction varied by at most 0.04 when 0, 0.5 or 1 µs was discarded. Because the S2 starts differ between states, these counts and time fractions describe the design and are not a measure of nucleotide-state preference, and the nine ternary runs are not an association frequency: all six S1 runs started on ECD1 and were direct throughout 0.5–5 µs, all six S3 runs started at the membrane, and the three S2 ATP-bound runs started ternary. Only S1 and S3 are matched between the two states and give like-for-like comparisons: S1 gave the same outcome in both states (all three runs direct), and in S3 two of three ATP-unbound and three of three ATP-bound runs ended ternary (Fisher exact *P* = 1.0), a difference that three runs per cell cannot resolve.

### 3.3 Once formed, the ternary configuration persists for microseconds

In S2 ATP-unbound run 3, which began with ApoA1 9.1 Å from ABCA1 and 27.8 Å from the membrane, ApoA1 touched ECD1 within 2 ns and added membrane contact at 0.27 µs, then remained ternary for 97% of the remaining frames (Fig. 2a; Table 1); in the other two S2 ATP-unbound runs, which began in the same position, it first touched ABCA1 at 41 and 78 ns and the runs ended direct. In every system and state the joint distributions of ApoA1–ABCA1 and ApoA1–membrane distances separated into distinct direct, ternary and membrane-only basins (Fig. 2b). In the six runs that formed the ternary configuration during the simulation and ended in it, it was retained for 90–100% of the subsequent frames; in the three S2 ATP-bound runs that started ternary it was retained for 77, 97 and 30% (Fig. 2c). S2 ATP-unbound run 1 formed it only transiently (0.5% of frames) and ended direct. In the nine ternary runs ABCA1 contact was the more consistent of the two: it was missing in at most 1.4% of frames from 0.5 to 5 µs, whereas membrane contact was missing in 15.5 and 68% of frames in S2 ATP-bound runs 1 and 3 and in none of the other seven (Table 1; Fig. 2d). The S3 ATP-bound runs started 7.1 Å from ABCA1, only 1.1 Å beyond the contact cut-off, and were ternary within the first nanoseconds; formation of the ternary configuration from a start beyond contact distance of ABCA1 (9.1–11.2 Å) is therefore represented by three ATP-unbound runs (S2 run 3 and S3 runs 2 and 3), with the first ABCA1 contact at 2, 19 and 296 ns and the first ternary frame at 0.02–0.30 µs.

**Figure 2.**
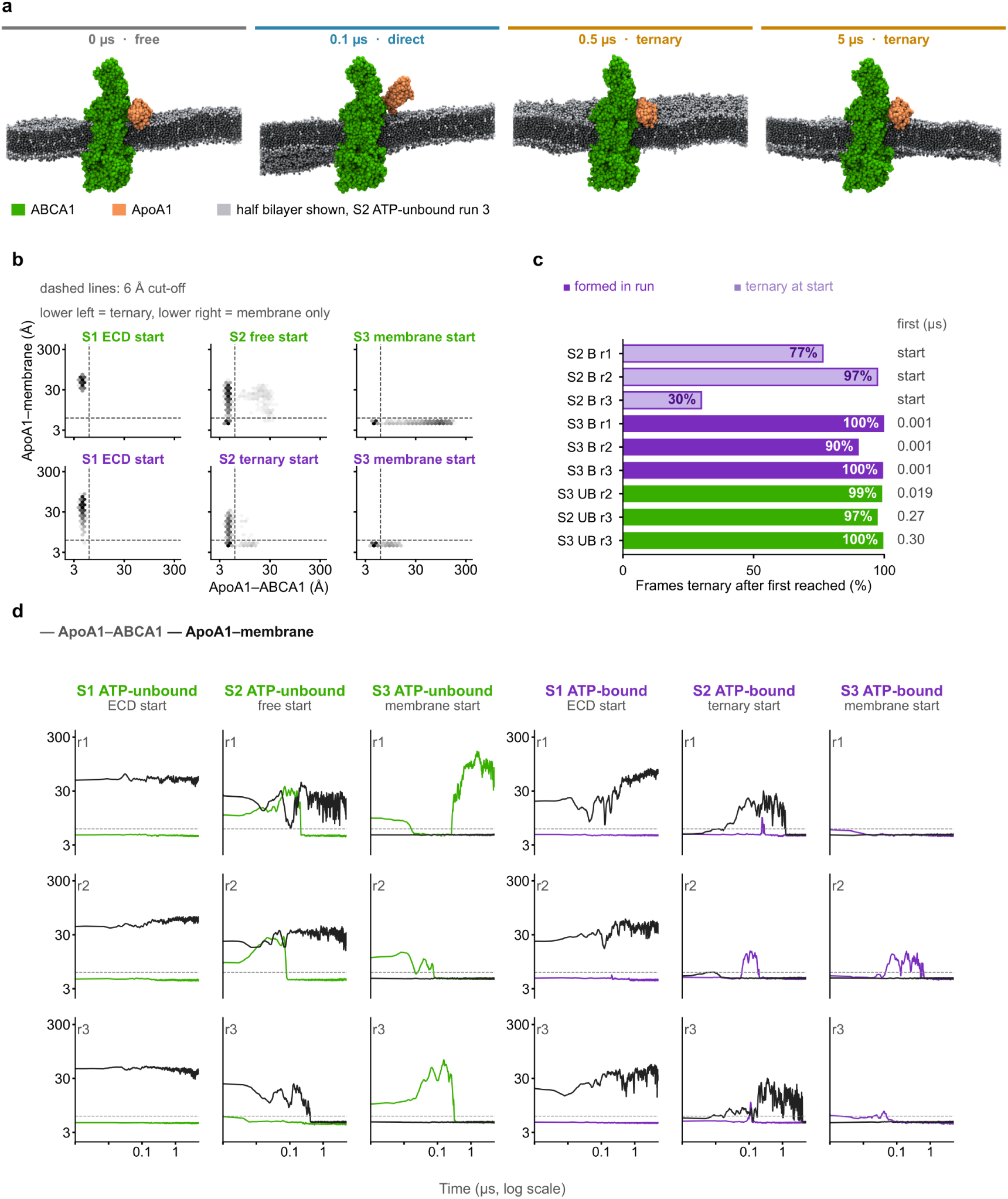
The ternary configuration, once formed, is retained. (a) Four frames of S2 ATP-unbound run 3, the S2 run that starts 9.1 Å from ABCA1 and reaches the ternary configuration (ABCA1 green, ApoA1 orange, lipids grey; beads at Martini size). (b) Joint distribution of ApoA1–ABCA1 and ApoA1–membrane (extracellular phosphate) minimum distances over all frames of each system and state; dashed lines, 6 Å. (c) Fraction of frames spent ternary after first reaching it, for the nine runs that end ternary; pale bars, runs that start ternary; right column, time of first ternary frame. (d) Distances (colour, ABCA1; black, membrane; 9 ns running mean) for every run on a log time axis; the configuration of every run over time is in Fig. 1d.

### 3.4 The ternary configuration is not a chance co-localisation, and membrane binding does not weaken the ABCA1 contact

The controls of this section are collected in supplemental Fig. S5: chance contact (supplemental Fig. S5a), interaction energies (supplemental Fig. S5b), persistence of the contact residues in time (supplemental Fig. S5c) and agreement of poses between runs (supplemental Fig. S5d). Whether ApoA1 stays on ABCA1 simply because a membrane-bound protein next to a large ectodomain would touch it anyway was tested with a geometric baseline. In 91 frames per run, ApoA1 was re-placed as a rigid body at 1,000 random lateral positions and orientations on the same membrane, keeping its height and tilt (Section 2.10). Random placement touched ABCA1 in 0.31–0.65% of placements (about 5% were rejected for overlap), whereas ApoA1 touched ABCA1 in 98–100% of the frames of 17 of the 18 runs (all but S3 ATP-unbound run 1, which ended on the membrane alone), about 150–320 times more often than chance (supplemental Fig. S5a; supplemental Table S2A). The baseline ignores diffusion, and frames within a run are correlated, so the comparison is made per run and is not a significance test.

Contact, once made, was kept. The only run in which ApoA1 left ABCA1 after touching it was S3 ATP-unbound run 1 (first contact at 14 ns, none after 0.5 µs); in no other run was contact absent in more than 3% of the analysis frames. Of the 25 combinations of run and hotspot segment with occupancy ≥ 0.30, 18 (72%) were, with gaps of up to 5 ns closed, a single contact lasting at least 90% of the 4.5 µs window (supplemental Table S2B), and the set of ABCA1 residues touched by ApoA1 overlapped between frames 1 ns and 1 µs apart with a Jaccard index of 0.86 and 0.66 (mean over runs; supplemental Fig. S5c). The interface is therefore a stable footprint that drifts slowly; it did not roll across the ectodomain.

Interaction energies were obtained by rerunning the trajectories with energy groups (Section 2.11; supplemental Fig. S5b). The ABCA1 contact did not depend on the membrane contact. In the two runs that switched between direct and ternary configurations (S2 ATP-bound runs 1 and 3) the ApoA1–ABCA1 energy was the same in both (−419 against −435 and −421 against −425 kJ mol⁻¹), as was the number of ABCA1 bead pairs within 6 Å (68 against 72 and 72 against 71), while the membrane added −485 to −1020 kJ mol⁻¹, so membrane binding did not weaken the ABCA1 contact (with the phosphate rule of Section 2.4 the two ABCA1 comparisons are −412 against −437 and −426 against −418 kJ mol⁻¹). In the nine ternary runs the median ApoA1–ABCA1 energy was −432 kJ mol⁻¹ (−328 to −690; supplemental Table S2A) and the median ApoA1–membrane energy −949 kJ mol⁻¹ (−485 to −1162). Normalised by contact size the two interactions are equally strong: ApoA1 had a median of 71 bead pairs within 6 Å of ABCA1 (53–118) and 154 with lipid (78–182), and the energy per bead pair was −6.2 kJ mol⁻¹ for both (ABCA1 −6.8 to −5.7, lipid −6.4 to −6.2; ratio of the two 1.01, 0.91–1.10; supplemental Table S2C), the same as with pairs within the 11 Å cut-off (−0.63 kJ mol⁻¹ for both). The larger membrane term therefore reflects a larger membrane footprint, not a stronger contact. The ABCA1 energy was less negative in ternary runs than in the eight direct-only runs (median −432 against −685 kJ mol⁻¹) because the ternary runs have smaller ABCA1 interfaces (median 71 against 117 bead pairs within 6 Å) at the same energy per pair (−6.2 against −6.1 kJ mol⁻¹). The interactions are dominated by Lennard-Jones packing: the Coulomb term was 1–5% of the ApoA1–ABCA1 energy and about 5% of the ApoA1–lipid energy. In the nine ternary runs POPI carried the largest share of the lipid energy (mean −373 kJ mol⁻¹, 40% of the total, against 10% of the lipids in the bilayer), followed by POPC (−206) and POPE and POSM (about −90); the segment energies while in contact ranged from −45 (437–442) to −283 kJ mol⁻¹ (1434–1447; supplemental Table S2B).

### 3.5 ApoA1 docks on eight extracellular segments of ABCA1, shifting from ECD1 to ECD2 in ATP-bound runs that start at the membrane

Fig. 3 shows the contacted segments on the structure (Fig. 3a,b), the contacting residue pairs (Fig. 3c), segment use in each run (Fig. 3d), the domain footprint (Fig. 3e) and the overlap between systems and states (Fig. 3f). Eight ABCA1 segments met the hotspot criterion (occupancy ≥ 0.30 in at least two of three replicates of a system and state): 159–165, 202–217, 229–240, 349–360, 437–442, 466–472 and 478–486 in ECD1, and 1434–1447 in ECD2 (Fig. 3a,b; Table 2). Contacts were confined to the ECDs, with at most six TMD residues per trajectory and none in the NBDs or regulatory domains (Fig. 3e). Pooled over all 18 runs, no residue reached occupancy 0.30 in more than four: residues 214 and 217 in three ATP-unbound and one ATP-bound run, and 1440–1443 in four ATP-bound runs. Among the nine ternary runs the maximum was also four (1440–1443). Fifteen TMD residues reached this occupancy in at least one run, none in more than two. The hotspots therefore mark encounter surfaces that depend on the start and the nucleotide state, not one binding site (supplemental Fig. S6a,b). Segment use depended on the system and state (Fig. 3d). The S1 ATP-unbound interface was the most extensive and reproducible, using 159–165, 202–217, 437–442, 466–472 and 478–486, with seven residue pairs in contact in all three replicates (Fig. 3c). S1 ATP-bound runs used 202–217 and 229–240; S2 and S3 ATP-unbound runs used 349–360 (four of nine ATP-unbound runs) and, in one S2 run after 3 µs, 478–486. In contrast, the four S2 and S3 ATP-bound runs with a hotspot all used the ECD2 segment 1434–1447, and ECD2 carried most contacted residues in these six runs (8–19 ECD2 against 0–8 ECD1 residues per run). Only two pairs of systems shared more contacted residues than expected from a block-permutation null: S2 and S3 ATP-bound (Jaccard index 0.44, q = 0.0075, centred on 1434–1446) and S2 and S3 ATP-unbound (0.15, q = 0.048) (Fig. 3f). Hotspot calls were stable within runs: all 25 run–segment combinations above 0.30 in either half of a trajectory were above it in both halves. None of the segments overlaps the proposed 564–592 lipid gateway (17), and none contains a ClinVar pathogenic or likely pathogenic variant (Table 2).

**Figure 3.**
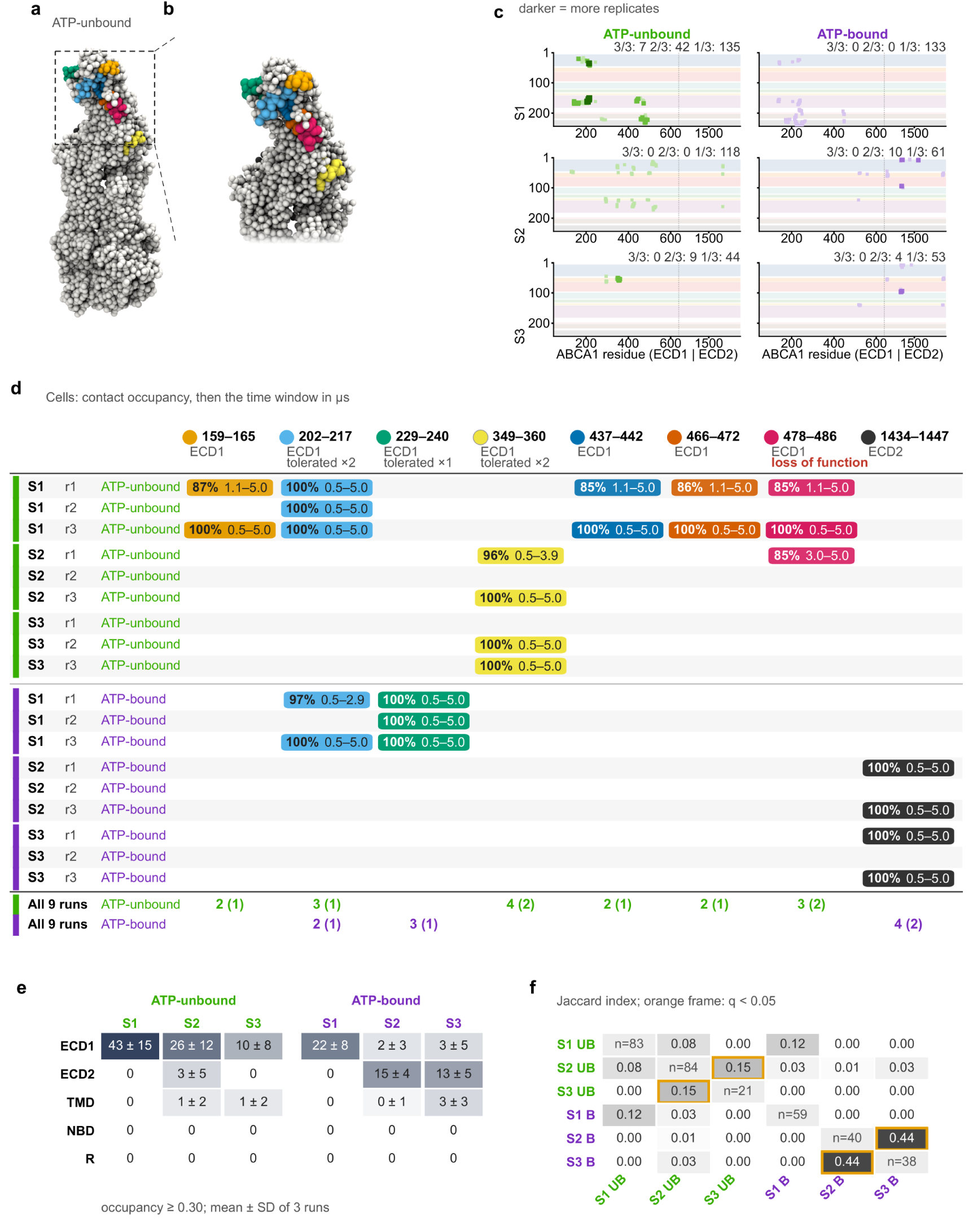
ApoA1 docks on eight extracellular segments of ABCA1 whose use depends on the start. (a) ABCA1 (ATP-unbound) with the eight hotspot segments coloured; beads at Martini size. (b) ECD1 close-up, beads enlarged. (c) Residue pairs in contact in ≥30% of frames, per system and state; darker, in more replicates; y axis, ApoA1 residue; bands, helices. (d) Hotspot segments per run: segment within 6 Å of ApoA1 in ≥30% of frames (0.5–5 µs), with the span of the longest continuous contact (gaps ≤5 ns merged); bottom rows, number of runs with the segment among the nine runs of the nucleotide state (in parentheses, the number of systems with at least one such run). A hotspot segment is a residue stretch with occupancy ≥0.30 in ≥2 of the 3 trajectories of a system and state. (e) ABCA1 residues with occupancy ≥0.30 per domain, mean ± SD over the three runs of each system and state. (f) Jaccard overlap of the contacted residues between systems and states; orange frame, Benjamini–Hochberg q < 0.05 against a block-permutation null.

**Table 2.** ABCA1 hotspot segments with their conservation, variation and published function. Runs: of nine per nucleotide state, those in which the segment is a hotspot. Published residues: loss-of-function / tolerated, from the literature set. ConSurf grades run from 1 (variable) to 9 (conserved). ClinVar and gnomAD columns count residues with at least one pathogenic or likely pathogenic ClinVar missense variant, or with a gnomAD missense variant; REVEL is the highest score among them. The supplemental Excel file gives the full version, with variant counts and sequences.

| **Segment** | **Domain** | **Runs with segment, unbound / bound (of 9)** | **Published loss-of-function / tolerated residues** | **Mean ConSurf grade, unbound / bound** | **Residues with mean ConSurf grade ≥ 8** | **ClinVar P/LP residues** | **Residues with gnomAD missense** | **Max REVEL** |
|---|---|---|---|---|---|---|---|---|
| 159–165 | ECD1 | 2 / 0 | 0 / 0 | 4.1 / 4.0 | 0 | 0 | 6 of 7 | 0.66 |
| 202–217 | ECD1 | 3 / 2 | 0 / 2 | 4.0 / 3.6 | 1 | 0 | 10 of 16 | 0.78 |
| 229–240 | ECD1 | 0 / 3 | 0 / 1 | 4.4 / 4.8 | 2 | 0 | 9 of 12 | 0.75 |
| 349–360 | ECD1 | 4 / 0 | 0 / 2 | 5.1 / 5.5 | 1 | 0 | 10 of 12 | 0.86 |
| 437–442 | ECD1 | 2 / 0 | 0 / 0 | 4.7 / 4.8 | 0 | 0 | 3 of 6 | 0.84 |
| 466–472 | ECD1 | 2 / 0 | 0 / 0 | 5.1 / 5.1 | 2 | 0 | 6 of 7 | 0.87 |
| 478–486 | ECD1 | 3 / 0 | 2 / 0 | 4.1 / 4.1 | 0 | 0 | 8 of 9 | 0.93 |
| 1434–1447 | ECD2 | 0 / 4 | 0 / 0 | 4.0 / 3.6 | 0 | 0 | 11 of 14 | 0.96 |

The segments rest to different degrees on experimental coordinates. All three segments that were hotspots in ATP-bound runs (202–217, 229–240 and 1434–1447) are fully resolved in 7TBW, and the segments of ATP-unbound runs are resolved in 5XJY apart from residues 349–351. In the later nucleotide-free structures 7TC0 and 7TBY, however, 159–165, 202–217 and 229–240 have no coordinates, as they lie in an unresolved stretch of ECD1 (about residues 134–249). Among the segments that could be compared, 349–360 and 437–442 differed from 5XJY by 0.9 and 1.6 Å after ECD superposition, 478–486 (six of nine residues resolved) by 1.7 Å, 1434–1447 by 1.3–2.2 Å, and 466–472 by about 6 Å.

Poses did not converge across starting positions. After superposition on the ABCA1 ectodomain, the ApoA1 backbone differed by 4–22 Å (RMSD without refitting) within a run that stayed on ABCA1 and by 14–140 Å between such runs (supplemental Fig. S5d); in S3 ATP-unbound run 1, where ApoA1 left ABCA1 and stayed on the membrane, the spread within the run was 134 Å and the distance to every other run 122–199 Å. The closest pairs were replicates that share a start (S1 ATP-unbound runs 1 and 3, 14 Å; S3 ATP-unbound runs 2 and 3, 21 Å) and the ATP-bound S2 and S3 runs on ECD2 (22–51 Å), whereas ATP-unbound runs from different systems that stayed on ABCA1 were 33–113 Å apart; no single pose was shared across the starts.

### 3.6 ApoA1 engages ABCA1 and the membrane through largely separate surfaces

Within ternary frames, the ApoA1 residues that contacted ABCA1 in at least 30% of frames (mean of the nine ternary runs) were the N-terminus (residues 8–9), H2 (51–62) and a short stretch of the H3–H4 loop (94–97), and those that contacted lipid were residues 24–62 and 69–72 (H1–H3), the start of H7 (143–162) and the C-terminal region (214–242, H9–H10); the two sets occupied largely different faces of the protein (Fig. 4a). Over all frames of each run, which includes the direct runs, the contacts with ABCA1 were distributed differently (Fig. 4b): H7 (about 150–170) in S1 and in S2 ATP-unbound runs, H10 (about 220–240) in S1 only, H1 in S1, S2 and S3 ATP-bound runs, H2 in S2 and S3 runs, and the loop 88–100 in S2 and S3 ATP-bound runs. Residues that touched both partners in the same frame in at least 30% of ternary frames occurred in four of the nine ternary runs, mainly in H2 (residues 45–62 in S2 ATP-bound run 2 and 50–58 in S3 ATP-bound run 2, up to 97% and 95% of frames), and no residue did so in three or more runs (Fig. 4c). Averaged over the nine ternary runs, protein and lipid contacts overlapped in sequence mainly in H2 (residues 49–62); in H7 the contact with ABCA1 stayed at or below 0.11 of ternary frames (Fig. 4a). Thus ApoA1 bridges the two partners with distinct surfaces rather than through a single shared site.

**Figure 4.**
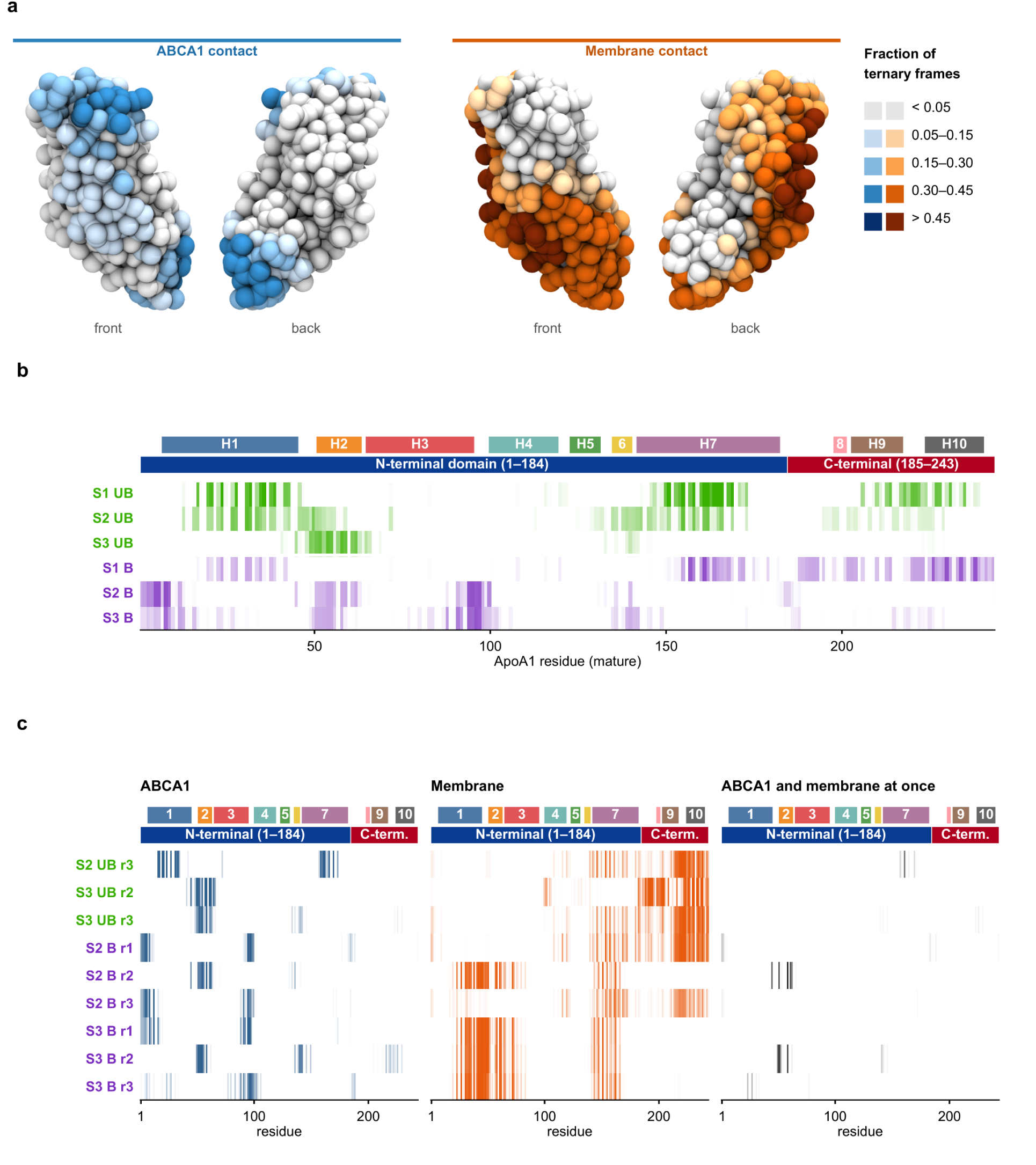
ApoA1 engages ABCA1 and lipid through largely separate surfaces. (a) ApoA1 surface coloured by the fraction of ternary frames in which each residue contacts ABCA1 (blue) or membrane lipid (orange); front and back. (b) ApoA1 residues in contact with ABCA1 in each system and state (mean occupancy of three runs); bars above, N-terminal domain (1–184), C-terminal domain (185–243) and helices H1–H10. (c) Ternary frames only, for each of the nine runs that become ternary: fraction of those frames in which each residue touches ABCA1, the membrane, or both at once (the third column counts a residue only in frames in which it is in contact with ABCA1 and with a membrane lipid at the same time).

### 3.7 Contacts reach the sterol-exit pocket of ECD1 and the N-terminal hinge of ApoA1 but spare most loss-of-function sites

Fig. 5 sets the contacts against published data: features of the ABCA1 ectodomain (Fig. 5a), the sterol-exit pocket (Fig. 5b), ApoA1 (Fig. 5c), loss-of-function variants among phosphatidylinositol-preferential residues (Fig. 5d) and a cavity cholesterol site (Fig. 5e). Two hotspots line the sterol-exit pocket of ECD1, the aromatic cluster (F273, W278, W458, F466, Y482) that holds a sterol-like density in the cryo-EM structures (16).

**Figure 5.**
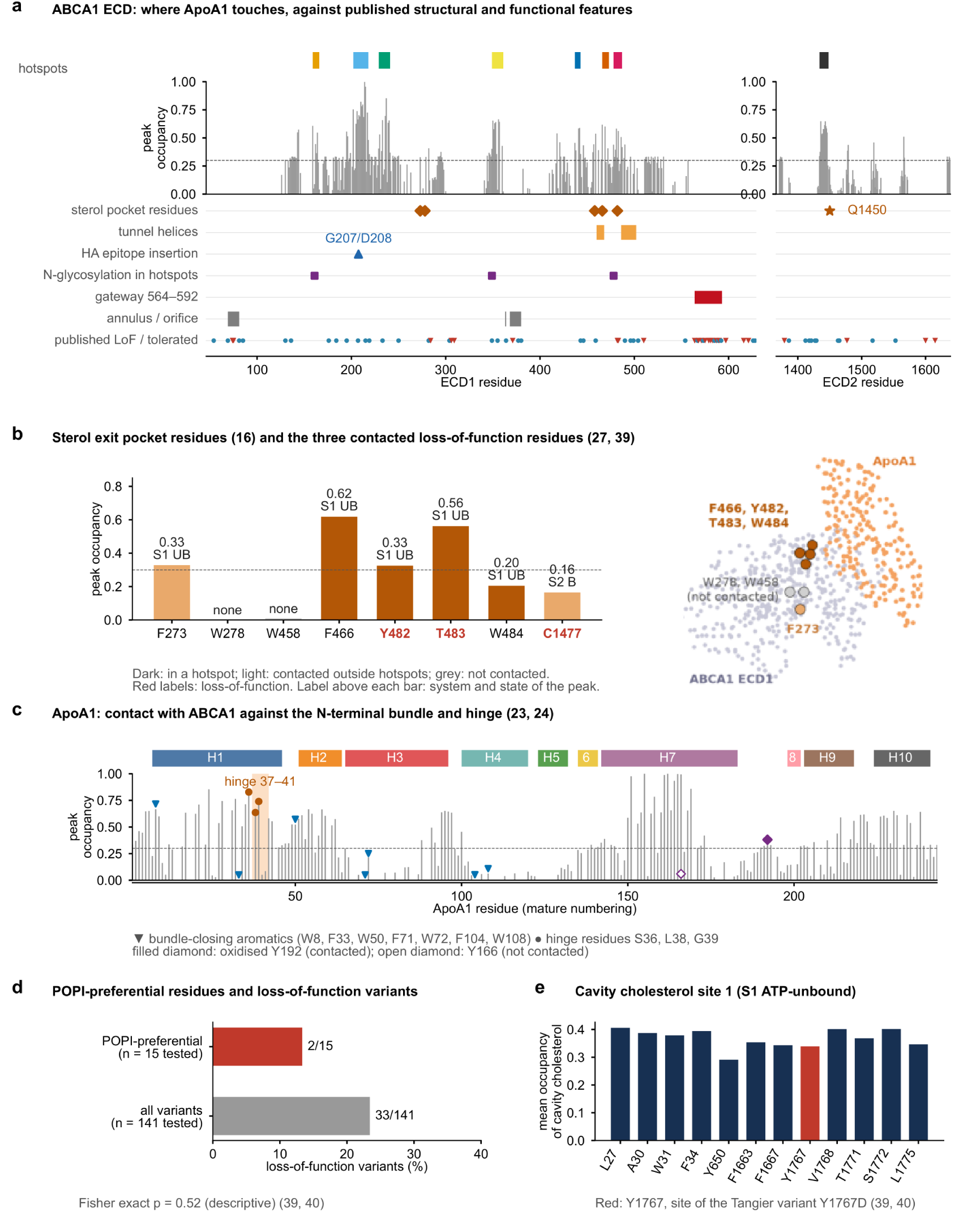
ABCA1 and ApoA1 contacts against published structural and functional data. (a) ABCA1 ECD1 and ECD2: the eight hotspot segments (colours as in Fig. 3); peak contact occupancy per residue (grey stems; mean of three runs, maximum over the six systems and states; dashed line, 0.30); and literature features: residues that line the sterol exit pocket of ECD1 (F273, W278, W458, F466, Y482 (16)), the tunnel helices 460–467 and 486–501 (16), the HA epitope insertion between G207 and D208, the N-glycosylation sites inside hotspots (N161, N349, N478), the gateway 564–592 and annulus/orifice segments (17), Q1450 (reference residue of the ECD rotation) and published loss-of-function (red triangles) and tolerated (blue dots) residues. The contacted loss-of-function residues are Y482 and T483 (ECD1) and C1477 (ECD2); the gateway and the annulus were never contacted. (b) Peak occupancy of the sterol-pocket residues, the adjacent T483 and W484 and the contacted ECD2 residue C1477, with the system and state of the peak above each bar (UB, ATP-unbound; B, ATP-bound); dark bars lie in a hotspot, light bars outside the hotspots, grey bars were not contacted; bars are three-run means, whereas a residue counts as contacted when its occupancy is ≥0.30 in at least one trajectory; red labels, the three contacted loss-of-function residues (Y482C narrows the tunnel (16) and is stabilised at the surface by ApoA1 (39); T483P is not stabilised by ApoA1 (39); C1477R reduces ApoA1 crosslinking (27)). Inset: backbone beads of ABCA1 ECD1 (grey) and ApoA1 (orange) in S1 ATP-unbound run 1 at 5 µs, with the pocket residues as large beads; W278 and W458 were not contacted. (c) ApoA1 peak contact occupancy with ABCA1 against the hinge (residues 37–41), the aromatic and cation–π residues that hold the N-terminal bundle closed (triangles), residues S36, L38 and G39 at and next to the hinge (circles) and the oxidised tyrosines Y192 (filled diamond, contacted) and Y166 (open diamond, not contacted). Peak occupancies: W8 0.67, W50 0.52, R61 0.52, S36 0.83, L38 0.64, G39 0.74; the reproducible core pair L214–S36 of S1 ATP-unbound involves the hinge. (d) Loss-of-function variants among those tested by Teigen et al. at POPI-preferential residues (2 of 15) and among all tested variants (33 of 141); Fisher exact *P* = 0.52, descriptive. (e) Cavity cholesterol site 1 (S1 ATP-unbound): mean occupancy of cholesterol at each lining residue; Y1767 (red) is the site of the Tangier variant Y1767D. Conservation and variant tests are in supplemental Fig. S8; the comparison with published observations is Table 3.

**Table 3.** Comparison of the simulations with published experiments.

| **Published observation** | **Source** | **Observation in these simulations** | **Relation** |
|---|---|---|---|
| ApoA1 binds ECD1, not ECD2 | (28) | Contacts are on ECD1 in S1 and the ATP-unbound runs; in the six ATP-bound S2 and S3 runs most contacted residues are in ECD2 | Test, met in part: ECD1 in S1 and the ATP-unbound runs, ECD2 in the ATP-bound S2 and S3 runs |
| ApoA1 binds with an HA epitope between G207 and D208 | (28, 29) | 202–217 is the most reproducible segment, with core residue pairs in all three S1 ATP-unbound runs | Compatible only: a tolerated insertion cannot test the contact |
| Aromatic sterol exit pocket of ECD1 (F273, W278, W458, F466, Y482) | (16) | Hotspots 466–472 and 478–486 contain F466 and Y482, and F273 is also contacted (W278 and W458 are not); all in ATP-unbound runs | Compatible only: pocket accessible to ApoA1 |
| Loss-of-function ECD residues Y482, T483 and C1477 have sterol-pocket or ApoA1-interaction annotations (T483P not stabilised by ApoA1; C1477R reduces crosslinking) | (27, 39) | Only three of 25 loss-of-function residues are contacted, fewer than tolerated ones (16 of 37); the three have sterol-pocket or ApoA1-interaction annotations | Test, met in part |
| Most loss-of-function variants reduce cell-surface ABCA1 | (39) | The other loss-of-function residues were not contacted | Test, met |
| ATP-dependent rotation of the ECDs (reference residue Q1450) | (16) | ATP-bound runs shift contact to ECD2 1434–1447, three residues before Q1450 | Compatible only (not tested directly) |
| Y1767 lines a cholesterol site; Y1767D is a Tangier variant with reduced cell-surface expression | (39, 40) | Y1767 occupancy 0.34 of cavity cholesterol in S1 ATP-unbound (Fig. 5e) | Compatible only (unrelated to ApoA1 binding) |
| ApoA1 binds PI(4,5)P<sub>2</sub>; ABCA1 flops it outward | (32) | POPI enriched 1.9-fold at ApoA1 and 2.9-fold at ABCA1 against a protein-free null | Compatible only: direction only (POPI is not PI(4,5)P<sub>2</sub>) |
| N-terminal bundle of ApoA1, hinge A37–Q41, must open for lipid binding | (24) | ABCA1 contacts W8, W50, R61 and the hinge residues S36, L38, G39; the core pair L214–S36 involves the hinge | Hypothesis: the hinge is among the contacted residues (31% of ApoA1 residues are contacted overall), but opening cannot occur in this model |
| Gateway residues 564–592 and the annulus pass phospholipid | (17) | Lipids reach the gateway edge (N567–K570); the buried gateway and annulus were never contacted | Not testable with unloaded ectodomains |
| Mutations R587W, Q597R, S1506L reduce crosslinking | (27) | Not contacted | Test, not met: the model lacks the loaded ectodomain |

Segment 466–472 contains F466 (ConSurf grade 9 in both states) on tunnel helix 460–467, and segment 478– 486 contains Y482, the conserved W484 and the first residue of tunnel helix 486–501 (16) (Fig. 5a,b). F273, outside the hotspots, was also contacted in S1 ATP-unbound (occupancy 0.33), whereas W278 and W458 were not. All pocket contacts occurred in ATP-unbound runs (S1, and S2 run 1 after about 3 µs). In the ATP-bound runs the ECD2 segment 1434–1447 took their place; it ends three residues before Q1450, the reference residue for the ∼28° ECD rotation between states (16), and contains the conserved W1436. Three hotspots contain N-glycosylation sites (N161, N349, N478), and C355 in 349–360 is reported to form a disulfide with C504 at the base of the tunnel (15).

On the ApoA1 side, the 76 residues that contacted ABCA1 fell in the N-terminal helices H1–H2 (residues 1– 62), the H3–H4 loop (88–100), H7 (143–173) and the C-terminal helices H9–H10 (210–238) (Fig. 5c). They include W8, W50 and R61 of the aromatic and cation–π cluster that holds the N-terminal bundle closed, and residues S36, L38 and G39 at and next to the hinge (peak occupancies 0.52–0.83) (24); the reproducible core pair L214–S36 of S1 ATP-unbound involves the hinge. The C-terminal cholesterol site of ApoA1 (site I (23)) was under-represented (6 of 43 residues contacted, 14%, against 31% overall).

Against published functional data, contacts avoided loss-of-function residues. Of 25 ABCA1 ECD loss-of-function residues, three (Y482, T483, C1477) were contacted (occupancy ≥0.30; Section 2.5) in at least one trajectory and none in all three replicates, against 16 of 37 tolerated residues (odds ratio 0.18, 95% interval 0.06–0.74; Fisher exact *P* = 0.011, descriptive; supplemental Fig. S7); peak occupancy was correspondingly lower (median 0.00 against 0.03; Mann–Whitney *P* = 0.004; supplemental Table S3A). None of the 12 loss-of-function residues in the 564–626 gateway region was contacted. The 83 hotspot residues were no more conserved than randomly placed ECD segments of the same lengths (mean ConSurf grade 4.4 against a null mean of 5.2, *P* = 0.15), carried no ClinVar pathogenic or likely pathogenic variant (0.4 expected, *P* = 1.0), and were as often affected by gnomAD missense variation (76% against 75%, *P* = 0.85) (supplemental Fig. S8a–c; supplemental Table S3B). The 76 ApoA1 contact residues were likewise indistinguishable from the rest of the protein in conservation (mean grade 5.7 against 5.5, *P* = 0.51) and variation (supplemental Fig. S8b). The contact surface is therefore not under the sequence constraint expected of a specific, high-affinity interface, consistent with an encounter between an amphipathic apolipoprotein and a large ectodomain that is guided mainly by packing and local charge pairing.

### 3.8 Opposite-charge pairing surrounds a hydrophobic–polar core, but electrostatics contribute little to the interaction energy

Among contacts between charged side-chain beads of ABCA1 and ApoA1, 86 ± 9% were between opposite charges, against 50% expected from the composition of the interface; the excess was positive in all 17 runs that touched ABCA1 (mean 0.37, range 0.17–0.50), and a frame held on average 3.0 opposite-charge and 0.7 like-charge pairs (supplemental Table S4A). The complementarity did not arise from a single acidic patch meeting a basic one: the hotspot residues were mildly acidic (12 Asp/Glu and 6 Lys/Arg of 83) and the ApoA1 contact residues reflected the composition of ApoA1 as a whole (24% acidic, 17% basic; *P* = 0.22 and 0.57). Individual salt-bridge-like pairs were transient; only three reached 0.30 of contact frames in two of three runs of a system (K143–D168 in S1 ATP-unbound, D357–K59 in S3 ATP-unbound and K1519–D9 in S2 ATP-bound), and none in all three (supplemental Table S4B). The reproducible core of S1 ATP-unbound (L206–H162, D208–H162, V211–H155, S212–H155, L214–S36, L214–H155, C215–R151; ABCA1 residue first) is instead hydrophobic and polar, so local charge complementarity surrounds a non-electrostatic core.

The interaction energies point the same way: the Coulomb term was only 1–5% of the ApoA1–ABCA1 energy (Section 3.4).

### 3.9 Phosphatidylinositol accumulates around both proteins, whereas cholesterol is excluded only from their shared lipid shell

In the ten runs in which ApoA1 touched the bilayer, local lipid composition departed from bulk around both proteins (Fig. 6a; per-run maps in supplemental Fig. S9a,b). Phosphatidylinositol (POPI) was enriched, and POPC depleted, in a ring at the ABCA1 transmembrane belt and in the footprint of ApoA1; the enrichment decayed to bulk within about 10 Å of ABCA1 and over 15–20 Å around ApoA1 (Fig. 6b). Because a 6 Å any-bead shell under-counts small molecules, we divided each lipid’s shell enrichment by that of a protein-free null built from the same protein footprints placed at random on the control bilayer (Section 2.8). Relative to this null, POPI was enriched 1.85-fold [1.51–2.30] among lipids touching only ApoA1, 2.85-fold [2.48–3.33] among those touching only ABCA1 and 2.85-fold [1.49–4.04] among those touching both (mean [min–max] over runs; Fig. 6c; supplemental Table S5A). Cholesterol was not depleted at either protein alone (1.43 [1.06– 1.85] at ApoA1; 1.00 [0.81–1.24] at ABCA1) but was depleted in the shared shell (0.38 [0.00–1.06]), although this estimate rests on few lipids and varies widely between runs. POPC was depleted to 0.70–0.78 in all three classes and the remaining lipids lay between 0.56 and 1.12. POPC preference was rare at the residue level (no ABCA1 residue preferred POPC in three or more of the six systems and states; supplemental Table S6A), so its depletion reflects displacement by POPI in a fixed composition rather than a specific interaction.

**Figure 6.**
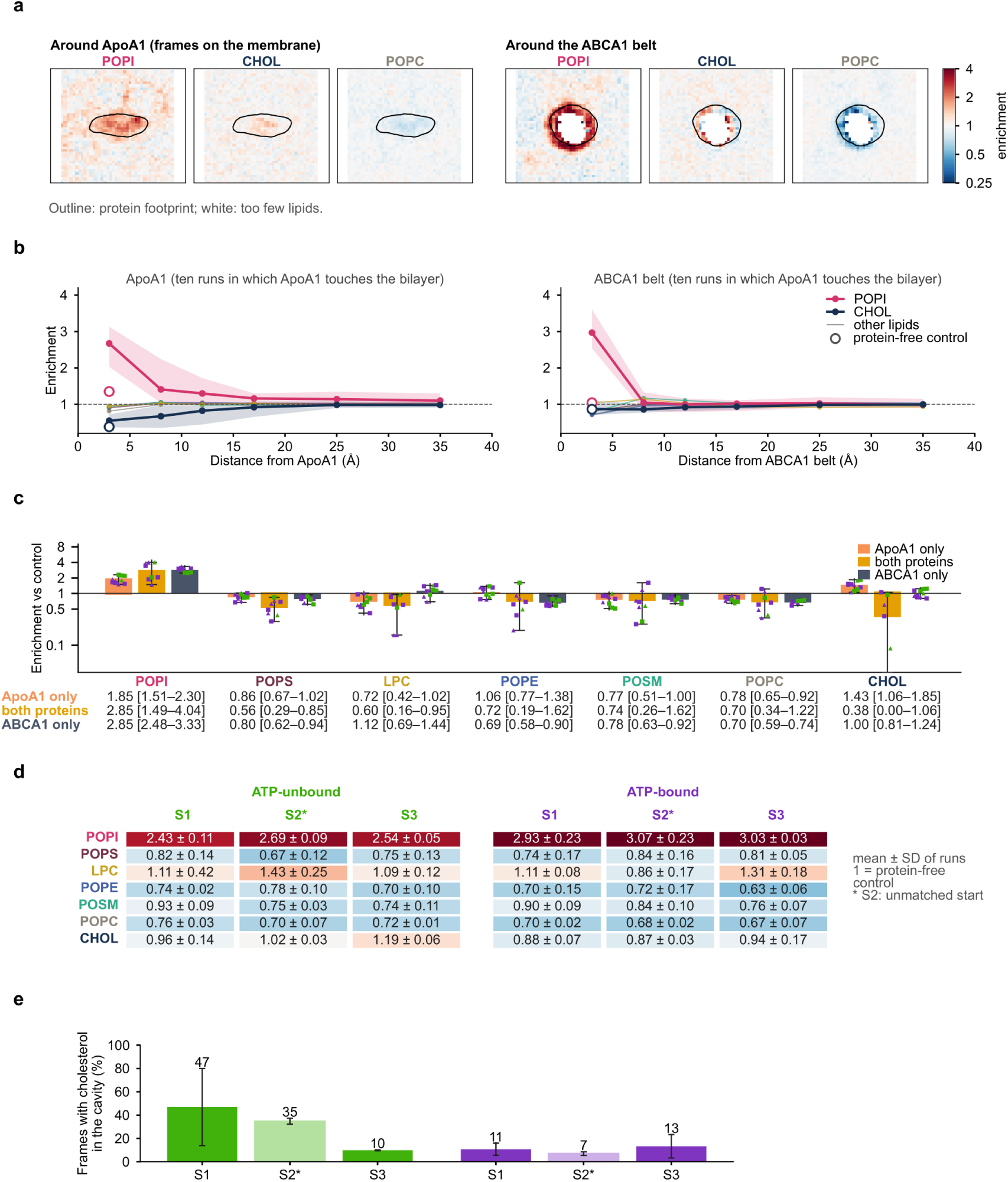
Lipids around ApoA1 and ABCA1, against a protein-free control. (a) Local lipid composition relative to bulk (log2) in the extracellular leaflet, added over the ten runs in which ApoA1 touches the bilayer, aligned on ApoA1 or on the transmembrane atoms of ABCA1; outline, protein footprint; white, too few lipids. The sum is for display only and no statistic is drawn from it; per-run maps are in supplemental Fig. S9. (b) Enrichment against distance from the protein surface (mean and min–max over the same ten runs: all three runs of S3 in both states, of S2 ATP-bound, and run 3 of S2 ATP-unbound); open circles, the protein-free null for the first shell. The null is the same shell calculation on a protein-free membrane with copies of the protein footprint dropped at random positions, so it contains the bias of the 6 Å shell rule (cholesterol is under-counted). (c) Enrichment divided by this null for lipids touching ApoA1 only, both proteins, or ABCA1 only (each extracellular-leaflet lipid counted once per frame, every 20 ns, 0.5–5 µs); bars from 1 to the mean of runs, whiskers min–max (a value of 0 is drawn at the axis floor; dots, individual runs, green ATP-unbound and purple ATP-bound, circle S1, triangle S2, square S3); values below, mean [min–max]. (d) The same for lipids touching ABCA1 only, in each of the six systems and states, mean ± SD of three runs. S1 and S3 start alike in both states and are the matched comparisons; * S2 starts free (unbound) or ternary (bound) and is not matched. (e) Frames with cholesterol in the ABCA1 transmembrane cavity, mean ± SD of three runs per system and state; pale bars, S2 (unmatched start); ATP-unbound left, ATP-bound right. S1 47% vs 11%, S3 10% vs 13% (unbound vs bound). The difference between states is seen in S1 only, where the spread of the three unbound runs is large.

Nucleotide state modulated the ABCA1 lipid shell in the two matched systems. With ATP bound, the null-normalised shell held more POPI (2.93 and 3.03 against 2.43 and 2.54 in S1 and S3) and, less consistently, less cholesterol (0.88 and 0.94 against 0.96 and 1.19) (Fig. 6d). The ProLint contact index showed the same direction in all three systems (log2 change +0.29 for POPI, +0.30 for POPE, −0.61 for cholesterol and −0.30 for POPC; q ≤ 0.025, system-stratified permutation test; supplemental Table S5B; supplemental Fig. S10a,b). Cholesterol occupied the TMD cavity in more frames in ATP-unbound than ATP-bound runs in S1 (about 47% against 11%) but not in S3 (10% against 13%; Fig. 6e), and the three S1 ATP-unbound runs were heterogeneous (79, 49 and 13% of frames). The PI enrichment with ATP is therefore robust across matched systems, whereas the reduction in cavity cholesterol depends on the start.

### 3.10 Lipid-selective ABCA1 residues: phosphatidylinositol at the transmembrane belt and palmitoylation sites, cholesterol on aliphatic TM faces

To locate lipid selectivity on ABCA1, we called a residue preferential for a lipid when that lipid made up at least 1.5 times its bilayer fraction of the residue’s contacts (summed occupancy ≥ 0.5) in at least two of three replicates. POPI-preferential residues were numerous (395 in at least three of the six systems and states; 292 transmembrane; 192 in all six) and lined TMD1 and TMD2, with few in the ECDs (13 of 395). Cholesterol-preferential residues were few (41 in at least three systems and states), all transmembrane and clustered on TM3 (10 residues), TM9 (7) and TM1 (6). Residue chemistry matched the lipid: cholesterol-preferential residues were enriched in aliphatic side chains (68% against 38% of other transmembrane residues; odds ratio 3.6; Bonferroni-corrected *P* = 0.001), POPI-preferential residues in aromatic side chains (18% against 11%; corrected *P* = 0.05), and POPS-preferential residues (25 in at least three systems and states, 19 of them transmembrane) in basic and aromatic side chains (corrected *P* = 0.08 and 0.07; transmembrane residues only, supplemental Table S6B).

Several lipid-selective residues have known functions. The N-terminal S-palmitoylation sites C3 and C23 preferred POPI in all six systems and states; serine substitution of C3, C23, C1110 and C1111 reduces palmitoylation, and substitution of C3 is annotated with loss of plasma-membrane localisation and reduced efflux (UniProt O95477). L11, in the intracellular coupling helix IH1 and a reported Golgi exit signal, preferred POPI in all six systems and states and cholesterol in three; L11P is a loss-of-function variant with an efflux of about 4% of wild type and reduced cell-surface ABCA1 (40). At the membrane-facing edge of the gateway, N567–K570 preferred POPI in three systems and states (occupancy 0.3–0.4), and K568A reduces phospholipid and cholesterol efflux by 60–65% (17), but the buried gateway (574–594) and the annulus segments were never contacted by lipid. In S1 ATP-unbound, cavity cholesterol occupied a site lined by TM1 (L27, A30, W31, F34), TM2 (Y650), TM8 (F1663, F1667) and TM11 (Y1767–L1775; occupancy 0.29–0.41 in two of three runs), which includes Y1767, the site of the Tangier variant Y1767D (Fig. 5e) (39, 40); a second site between TM5 and TM7 was occupied in all three S2 ATP-unbound runs (0.17–0.25). As a class, however, lipid-selective residues were not enriched for ClinVar pathogenic variants (POPI 3 of 395 against 13 of 1,866 elsewhere) or for loss-of-function variants tested by Teigen et al. (2 of 15 against 33 of 141; *P* = 0.52; Fig. 5d) (39, 40); they were, if anything, less conserved than the other transmembrane residues (ConSurf grade ≥ 8 in 39% of the 292 POPI-preferential and 29% of the 41 cholesterol-preferential residues, against 67% and 56% of the remaining transmembrane residues; Fisher *P* ≈ 10⁻¹² and 0.001), as expected for a largely non-specific anionic lipid shell (supplemental Table S6C,D).

## 4. Discussion

### 4.1 A ternary encounter state connects the direct-binding and membrane-remodelling models

The central result of this study is that monomeric ApoA1 can contact ABCA1 and the bilayer at the same time and can remain so for microseconds. Nine of the 18 trajectories ended in this ternary configuration. Three had started in it; the other six formed it, three of them from starts 9–11 Å from ABCA1 (all ATP-unbound, within 0.3 µs), and retained it for 90–100% of subsequent frames. Where one of the two contacts lapsed in these nine runs, it was mainly the membrane contact (Section 3.3). Published mechanisms treat ABCA1 binding and membrane binding as sequential steps (30, 31). Cellular studies distinguish a low-capacity site at which ApoA1 binds ABCA1 directly from a high-capacity, lipid-dependent site (30, 43), and Chambenoit et al. proposed that ApoA1 docks onto a lipid environment that ABCA1 creates (44). Qian et al. suggested from the structure that ABCA1 and the bilayer might bind ApoA1 cooperatively near the membrane surface, a postulation that they noted still awaited experimental consolidation (15). Our trajectories give that suggestion a molecular form: a state in which the acceptor touches the transporter’s ectodomain and the remodelled membrane simultaneously. Such a state could serve as the intermediate through which ApoA1 bound to ABCA1 transfers to, or draws lipid from, the adjacent membrane, and it reconciles the two models without requiring either to be wrong. The sampling does not establish the order of events or rates. Two controls argue against simple proximity: random placement of ApoA1 on the same membrane touched ABCA1 in under 1% of placements, and the ApoA1–ABCA1 interaction energy was unchanged when membrane contact was added within a run (Section 3.4). Fig. 7a–c summarises the sequence suggested by the simulations, with the lipid-handover step as a hypothesis that was not simulated.

**Figure 7.**
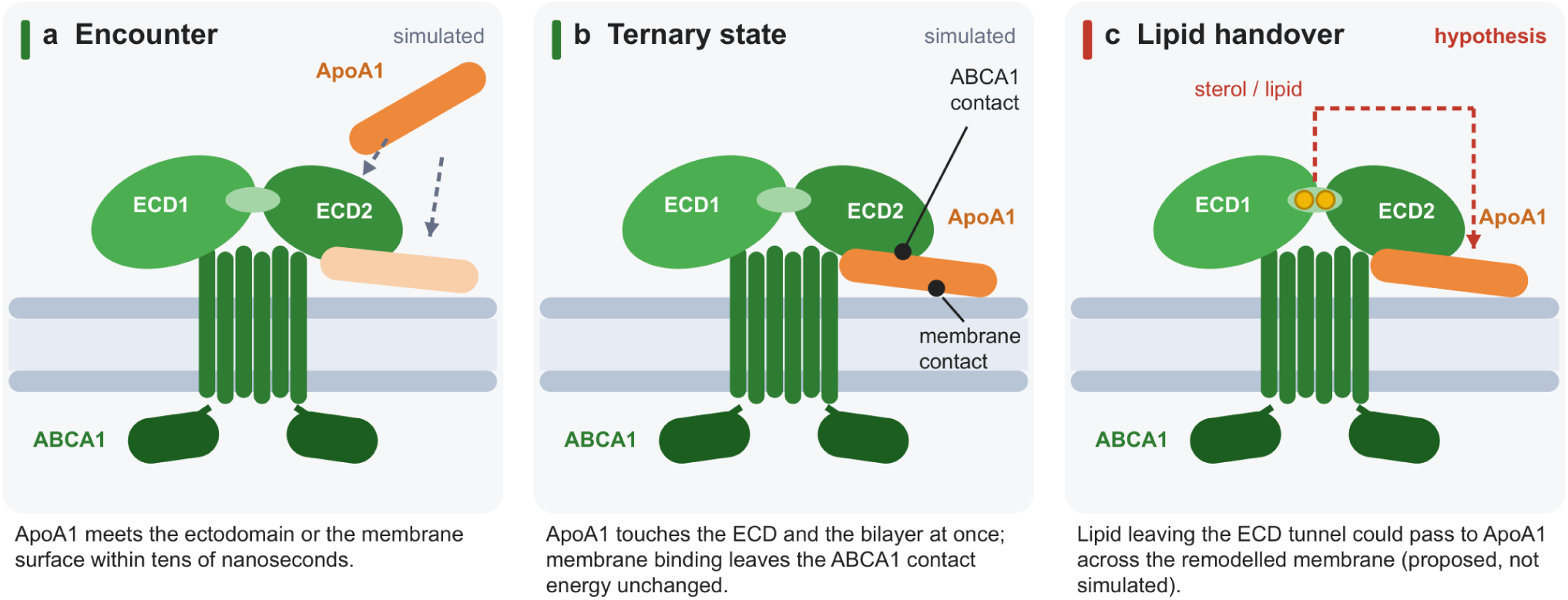
Proposed sequence (hypothesis). Schematic of the membrane-coupled encounter state suggested by the simulations. (a) Encounter: ApoA1 meets the ABCA1 ectodomain or the membrane surface within tens of nanoseconds (simulated). (b) Ternary state: ApoA1 touches ECD1 at the sterol-exit pocket (ATP-unbound) or ECD2 (ATP-bound, runs that start at the membrane) and the membrane at the same time; membrane binding leaves the ABCA1 contact energy unchanged (simulated, in the two runs that switched configurations; supplemental Fig. S5). (c) Lipid handover: lipid leaving the ECD tunnel could pass to ApoA1 across the remodelled membrane (proposed, not simulated). The poses and segments are those of the simulations; the handover in c is a hypothesis for the tests in Table 4.

**Table 4.** Testable predictions from the simulations.

| **Target** | **Proposed substitution** | **Basis in the simulations** | **Readout and expectation** |
|---|---|---|---|
| ABCA1 D357 with ApoA1 K59 | Charge reversal of each, and both together | Persistent pair in S3 ATP-unbound | ApoA1 crosslinking and efflux; rescue by the double reversal would indicate a specific pair |
| ABCA1 K143 with ApoA1 D168 | Charge reversal of each, and both together | Persistent pair in S1 ATP-unbound | ApoA1 crosslinking and efflux; rescue by the double reversal would indicate a specific pair |
| ABCA1 K1519 with ApoA1 D9 | Charge reversal of each, and both together | Persistent pair in S2 ATP-bound | As above, with ATP-bound or hydrolysis-trapped ABCA1 |
| ABCA1 ECD1 202–217 core (L206, D208, V211, S212, L214, C215) | Alanine and charge substitutions beside the tolerated G207/D208 insertion site | Reproducible core with ApoA1 H155, H162, S36 and R151 in all three S1 ATP-unbound runs | ApoA1 crosslinking and efflux; a reduction would show that the core matters although the loop tip tolerates an insertion |
| ABCA1 ECD2 1434–1447 (W1436) | Alanine scan; compare ATP-free and ATP-bound or trapped ABCA1 | Hotspot in the four ATP-bound S2 and S3 runs that had one, in none of the nine ATP-unbound runs | State-dependent change in ApoA1 crosslinking, which crosslinking to ECD1 alone does not predict |
| ApoA1 hinge region (S36, L38, G39) with W8, W50 and R61 | Hinge-weakening and hinge-stabilising substitutions (24) | ABCA1 contacts these residues; the closed model cannot open | ABCA1-dependent efflux and crosslinking; atomistic or enhanced-sampling runs of an openable ApoA1 |
| ABCA1 N161, N349, N478 | N to Q substitution or deglycosylation | The sites lie inside hotspots 159–165, 349–360 and 478–486, and the model has no glycans | ApoA1 crosslinking; an increase would show that the glycans mask the surface |

### 4.2 The ECD interface is an encounter surface positioned at the sterol exit

ApoA1 used a small number of ECD segments, and which segments it used depended on the starting geometry and nucleotide state. In S1 and the ATP-unbound runs the contacts lay on ECD1, in agreement with photo-crosslinking that assigns the principal ApoA1 site to ECD1 (28). The most reproducible segment, 202–217, contains the site of an HA epitope inserted between G207 and D208 in the functional ABCA1 used in that experiment, which still bound and crosslinked ApoA1 (28, 29); ABCA1 with an insertion at N349, in segment 349–360, also reaches the cell surface (29). In the ATP-unbound runs ApoA1 also reached the aromatic pocket in which a sterol-like density sits and from which cholesterol is proposed to exit towards acceptors (16). Two of the three contacted loss-of-function residues lie at this pocket: Y482C removes the sterol density and narrows the tunnel (16) yet is stabilised at the cell surface by ApoA1 (39), and T483P is not stabilised by ApoA1, which Teigen et al. read as defective interaction with the acceptor (39). The third, C1477, is in ECD2; C1477R reduces ApoA1 crosslinking (27) and was classed as binding-defective (15), although it is stabilised by ApoA1 in cells (39). Placing ApoA1 at the sterol exit is mechanistically attractive, because it would allow direct cholesterol handover from the ECD tunnel to the acceptor.

Four observations argue that this interface is an encounter surface rather than a specific, high-affinity binding motif. First, conservation and human variation do not distinguish contact residues from the rest of either protein, and published substitutions at contacted ApoA1 residues (e.g., R160V/H162A and Δ144–165) do not abolish ABCA1 binding, and crosslinking of ApoA1 mutants does not identify a single required ApoA1 domain (45). Second, the reproducible S1 ATP-unbound core between ECD1 206–215 and ApoA1 H7 (151–162) and S36 is hydrophobic and polar, surrounded by transient, distributed charge complementarity. Third, only 3 of 25 loss-of-function ECD residues were contacted; most such variants reduce cell-surface ABCA1 (39) and act through folding or trafficking, so they are not expected to line the contact surface of a correctly folded, unloaded ectodomain. Fourth, the contacts have no residue-level consensus: pooled over all 18 runs, no ABCA1 residue reached occupancy 0.30 in more than four, and the most reproducible hotspot segment, 202–217, reached it in five (supplemental Fig. S6; supplemental Table S2B). The different starts and nucleotide states account for part of this spread, and 5 µs does not sample release and rebinding, so the result is consistent with an encounter surface but does not exclude a preferred site that these runs did not reach. Pose comparison points the same way: ApoA1 poses were 14–140 Å apart between runs that stayed on ABCA1 (Section 3.5). The gateway and annulus residues implicated in lipid export (R587, W590, Q597 and the charge-reversal mutants (17, 27)) were never contacted. For W590 this is compatible with experiment, because W590S loses efflux but retains full crosslinking to ApoA1 (27). Kawanobe et al. propose that ApoA1 reaches the gateway only after ATP hydrolysis or lipid loading reshapes the ectodomain (28), a state our unloaded structures do not represent. Lipids transported by ABCA1 also appear to be held temporarily within its ectodomains before release (46). Likewise, cell experiments show that ApoA1 binding to ABCA1 requires ATP binding and hydrolysis at both nucleotide-binding domains (29). The contacts here form with single ATP-free or ATP-bound conformations held by elastic networks, so they should not be equated with that hydrolysis-dependent binding; whether they represent an approach that precedes it remains to be tested. The shift to ECD2 1434–1447 in ATP-bound runs that started at the membrane, adjacent to the rotation reference residue Q1450 (16), is not predicted by crosslinking (28) and may reflect the rotated ECD presenting ECD2 towards a membrane-bound acceptor; this region has no functional data and is a direct target for testing.

On the ApoA1 side, ABCA1 contacted the N-terminal hinge region (S36, L38, G39) and the aromatic and cation–π residues W8, W50 and R61 that hold the N-terminal bundle closed (24). Weakening this hinge increases lipid binding and nascent HDL formation (24), so ABCA1 contacts a region of ApoA1 that must open for lipid binding. The closed conformer and its elastic network cannot open in our model, so whether contact at the hinge promotes opening is a prediction for atomistic or enhanced-sampling simulations. The C-terminal helix 10, which promotes ABCA1-dependent efflux (25, 26), was contacted in S1 only but was not preferred, probably because the closed conformer packs the C-terminal domain against the N-terminal bundle.

ABCA1 was simulated as a monomer, as in the available cryo-EM structures (15, 16) and the earlier simulations (17, 18). Single-molecule imaging indicates that most immobile ABCA1 at the plasma membrane is dimeric, that ApoA1 interacts with the dimer to generate discoidal HDL, and that dimer–monomer interconversion follows, with the dimer proposed to serve as a receptor for two ApoA1 molecules (47); lipid buildup in the monomeric ectodomain has in turn been proposed to trigger dimerisation and ApoA1 binding (17, 47). The encounter state described here involves one acceptor on a monomeric ectodomain and is therefore best read as a step that precedes or accompanies dimerisation rather than as the lipidation-competent complex. Whether the ECD1 segments contacted here stay accessible in a dimer or lie at its interface cannot be settled without a dimeric structure; crosslinking with dimerisation-deficient ABCA1 would distinguish the two.

### 4.3 An anionic lipid microenvironment shared by ABCA1 and ApoA1

Relative to a protein-free control, POPI accumulated next to ABCA1 in every system, including those in which ApoA1 never reached the bilayer, and next to ApoA1 wherever it touched lipid. Enrichment next to ApoA1 alone shows that the anionic environment is not solely a consequence of proximity to the transporter, and for ABCA1 alone a PI-enriched lipid shell was also described in the companion study (20). The selective residues (aromatic for POPI, basic and aromatic for POPS, aliphatic for cholesterol) are the expected chemistries for these lipids. POPI also carried the largest share of the ApoA1–lipid interaction energy (40% against 10% of the lipids; Section 3.4), which a sticky Martini 2 phosphatidylinositol parameter set would also give. An anionic lipid shell shared by both proteins is compatible with the specific binding of ApoA1 to PI(4,5)P₂, which ABCA1 translocates to the outer leaflet where it mediates ApoA1 binding and nascent HDL assembly (32).

POPI is not PI(4,5)P₂, our bilayer has a symmetric composition whereas phosphatidylinositol is largely cytosolic in cells, and Martini 2 phosphoinositide parameters may overestimate protein–PI association, so this result agrees with that experiment in direction without testing it. Cholesterol behaved differently: it was not depleted at either protein alone once the shell-geometry bias was removed, but was depleted where both proteins shared lipids, suggesting that the ternary interface favours phospholipid over sterol. Because that estimate rests on few lipids, it is a hypothesis for simulations with more sampling at the ternary interface. With ATP bound, the matched systems showed more PI in the ABCA1 shell, extending the state-dependent PI-enriched shell of the companion study (20) to the presence of the acceptor.

### 4.4 Agreement and disagreement with experiment

The simulations were not parameterised against any of the observations in Table 3, so agreements are independent and disagreements are informative, but the eleven comparisons are not equally informative, and Table 3 therefore separates those that could have contradicted the simulations from those that are only compatible with them. Four could have failed. One was met: the avoidance of trafficking-defective loss-of-function residues (39) (3 of 25 contacted against 16 of 37 tolerated residues). Two were met in part: ECD1 as the principal ApoA1 site (28), which holds in S1 and the ATP-unbound runs but not in the six ATP-bound S2 and S3 runs, and the sterol-pocket and ApoA1-interaction residues Y482, T483 and C1477 (27, 39), each contacted in at least one trajectory but none in all three replicates. One was not met: the extracellular-domain mutations R587W, Q597R and S1506L, which reduce crosslinking (27), were never contacted, which the unloaded ectodomain and closed ApoA1 may explain but we cannot show. Five comparisons are compatible but could not have failed: binding at a segment that tolerates an HA insertion (28, 29) (a tolerated insertion shows that the site is not critical, not that ApoA1 binds there), accessibility of the sterol-exit pocket (16), the ECD2 contact beside Q1450 (16), occupancy of the cholesterol site at Y1767 (39, 40), and PI enrichment in the direction expected from PI(4,5)P₂ binding (32). Contact at the ApoA1 hinge (24) is a hypothesis, because the closed conformer cannot open, and the gateway comparison cannot be made with unloaded ectodomains. The model would have been contradicted by contacts concentrated at the gateway or at many loss-of-function residues, or by extensive ApoA1 contact outside the ectodomains; none of these occurred (at most six transmembrane residues per trajectory and none in the nucleotide-binding or regulatory domains). The coarse-grained model resolves encounter, persistence and charge complementarity, but not affinities, hydrogen bonds or specific salt bridges. The candidate contacts named here (ECD1 202–217 and 466–486, ECD2 1434–1447, the pairs D357–K59, K143–D168 and K1519–D9, and the lipid-facing residues C3, C23, L11 and N567–K570) are therefore hypotheses for site-directed mutagenesis, crosslinking and atomistic refinement (Table 4; Fig. 7).

### 4.5 Choice of force field and limitations

Martini 2.2 was selected, although the newer Martini 3 is available (48). Protein–lipid interactions, which a large body of work shows Martini 2.2 to describe quite accurately (48), are central here, and recent comparisons favour it for them: Martini 3 gives faster lipid exchange and weaker lipid-binding-site specificity (49), overestimates protein-mediated lipid scrambling by an average of 66-fold relative to Martini 2.2, beyond measured rates (50), and gives weaker peptide–bilayer interactions (51). The shared force field allows comparison with our study of ABCA1 alone (20), but system construction and equilibration also differ, so differences cannot be attributed to ApoA1 alone. The choice has a cost for the protein–protein contact. Martini 2 is known to over-stabilise biomolecular interactions, including those of soluble and membrane proteins, and Martini 3 was developed in part to correct this (48); the effect has been characterised for transmembrane domains (52, 53) and for the polarisable variant 2.2P (54). Over-stabilised ApoA1–ABCA1 contact, including its long persistence, therefore cannot be excluded. The chance baseline and the within-run energy comparison show that the contact does not follow from proximity alone and does not depend on membrane binding, but they do not test its strength.

Three features bound the interpretation. First, the three systems are build procedures rather than independent samples of an association process: S2 combines a free start (ATP-unbound) with a ternary start (ATP-bound), replicates within a system differ only in random seed, and only one start (S2 ATP-unbound, 9.1 Å from ABCA1) lay away from both partners. The nine ternary runs are therefore not an association frequency, and the shift to ECD2 in the ATP-bound runs is a prediction rather than a measured state dependence. Second, the two ABCA1 states derive from different structures (5XJY, 4.1 Å (15); 7TBW, 3.1 Å (16); both solved in digitonin, by different groups and with differing assignments of the ectodomain disulfides and cytoplasmic topology (16)) because they are the endpoints of the companion study (20); nucleotide state and source structure are not separable here, and the later nucleotide-free structures 7TC0 and 7TBY were not simulated. Their missing density at 159–165, 202–217 and 229–240 suggests that this part of ECD1 is mobile, so the conformation it keeps under our elastic network is uncertain, and the different position of 466–472 in these structures means that the pocket contacts may depend on the 5XJY conformation (Section 3.5). Third, the model carries no N-glycans, which matters most for 159–165, 349–360 and 478–486, as they contain N161, N349 and N478. Taken together, 437–442 and 1434–1447, which have no glycosylation site and keep their position across structures to within about 2 Å, depend least on these modelling choices. In addition, a single elastically restrained ApoA1 conformer seeded all runs and cannot open; the transporter is a monomer (Section 4.2); the bilayer is symmetric and supplies PI rather than PI(4,5)P₂, with counter-ions only and no added salt, so the anionic-lipid and charge-pairing results are directional; 5 µs does not sample dissociation; the values reported are force-field interaction energies, not binding free energies; and the published residue sets come from screens that did not target the ApoA1 interface. Matched free starts in the ATP-bound state, ApoA1 conformers sampled from its cholesterol-dependent opening landscape (23), glycosylated ectodomains, atomistic refinement of the ternary configuration, and Gō-type potentials that allow more protein flexibility than elastic networks (48) are the natural next steps.

### 4.6 Testable predictions

The simulations nominate the tests in Table 4. The first three follow from residue pairs that persisted in the coarse-grained runs, and the others from the hotspot segments, the ApoA1 hinge and the glycosylation sites. The readouts are those of earlier work: ApoA1 photo-crosslinking or binding to cells expressing ABCA1 variants (28) and ABCA1-dependent efflux (27). Because the interface looks like an encounter surface, single substitutions are expected to have small effects, and a rescue by a double charge reversal would indicate a specific pair.

### 4.7 Conclusions

Coarse-grained simulations of full-length human ABCA1 with monomeric ApoA1 in a bilayer that reproduces the lipid composition of macrophage-derived 12 nm nascent HDL show that ApoA1 can contact the transporter and the membrane simultaneously and remain in this ternary configuration for microseconds. The contact with ABCA1 far exceeds the chance level for ApoA1 resting on the same membrane, and in the runs that switched between configurations membrane binding did not weaken it; per contacting bead pair the ABCA1 and membrane contacts have the same energy. ApoA1 docks on a small set of ECD segments, on ECD1 at the sterol-exit pocket and the epitope-tolerant segment 202–217 when ABCA1 is ATP-unbound, and on ECD2 1434–1447 in ATP-bound runs that start at the membrane, using surfaces that are distinct from those it presents to lipid and that include the N-terminal hinge whose opening drives lipidation. The interface combines a hydrophobic–polar core with distributed charge complementarity, differs between starting positions and lacks the sequence constraint of a specific binding motif, identifying it as an encounter surface. POPI is enriched around both proteins, and ATP binding increases PI around ABCA1. These results define a membrane-coupled encounter state (Fig. 7), and its residues and lipid interactions (Table 4) are hypotheses for mutational, crosslinking and atomistic tests.

## Data availability statement

System inputs (topologies, parameters, starting structures and equilibration files), the coarse-grained ApoA1 model, processed tables, source data for the figures, analysis code and the supplemental movies are deposited in Zenodo (https://doi.org/10.5281/zenodo.25084405). The data of the companion ABCA1-only study are available at Zenodo (21).

## Acknowledgments

The authors thank the Department of Computational Biology, the IIIT-Delhi HPC facility and the IT Department at IIIT-Delhi for computational resources.

## Author contributions

**Arvinpreet Kaur:** Conceptualization, Data curation, Formal analysis, Investigation, Methodology, Software, Validation, Visualization, Writing – original draft, Writing – review & editing. **Arjun Ray:** Conceptualization, Funding acquisition, Project administration, Resources, Supervision, Validation.

## Supplemental data

Supplemental data are provided with this preprint.

## Declaration of generative AI and AI-assisted technologies in the writing process

During the preparation of this work the authors used Claude (Anthropic, including Claude Code) and ChatGPT (OpenAI) to edit and refine the text, to assist in writing and checking analysis scripts, and to assemble tables and figure panels from the processed data. The authors designed the study and verified all outputs. After using these tools, the authors reviewed and edited the content as needed and take full responsibility for the content of the published article. The analysis scripts are deposited at Zenodo.

## Abbreviations

cryo-EM: cryogenic electron microscopy;
ECD: extracellular domain;
LPC: lysophosphatidylcholine;
NBD: nucleotide-binding domain;
PC: phosphatidylcholine;
PDB: Protein Data Bank;
PE: phosphatidylethanolamine;
PI: phosphatidylinositol;
PI(4,5)P_2_: phosphatidylinositol 4,5-bisphosphate;
PO4: phosphate bead;
POPE: palmitoyl-oleoyl phosphatidylethanolamine;
POPI: palmitoyl-oleoyl phosphatidylinositol;
POPS: palmitoyl-oleoyl phosphatidylserine;
POSM: palmitoyl-oleoyl sphingomyelin;
PS: phosphatidylserine;
RMSD: root-mean-square deviation;
TM: transmembrane helix;
TMD: transmembrane domain.

## Figures

Contact rule throughout: two molecules are in contact in a frame when any pair of their beads is within 6 Å (0.6 nm). The exception is the membrane contact that classifies configurations (direct, ternary, membrane only) and the membrane distances quoted with them: these are to the phosphate (PO4) beads of the extracellular leaflet (Section 2.4). The analysis window is 0.5–5 µs unless stated. The three simulation systems S1, S2 and S3 differ in the starting position of ApoA1 (and in the positions of the lipids built around the proteins); each system was simulated in the ATP-unbound and the ATP-bound state with three replicate trajectories, so there are 18 trajectories, and a system in one state is written, for example, S1 ATP-unbound. The three replicates of a system and state share one starting structure and differ only in random seeds, so they are not independent starting conditions. Green: ATP-unbound; purple: ATP-bound.

## References

1. Glomset, J. A. (1968) The plasma lecithin:cholesterol acyltransferase reaction. J Lipid Res. 9, 155–167

2. Rader, D. J., Alexander, E. T., Weibel, G. L., Billheimer, J., and Rothblat, G. H. (2009) The role of reverse cholesterol transport in animals and humans and relationship to atherosclerosis. J Lipid Res. 50 Suppl, S189–S194

3. Phillips, M. C. (2014) Molecular mechanisms of cellular cholesterol efflux. J Biol Chem. 289, 24020–24029

4. Sacher, S., Mukherjee, A., and Ray, A. (2023) Deciphering structural aspects of reverse cholesterol transport: mapping the knowns and unknowns. Biol Rev. 98, 1160–1183

5. Wang, X., Collins, H. L., Ranalletta, M., Fuki, I. V., Billheimer, J. T., Rothblat, G. H., Tall, A. R., and Rader, D. J. (2007) Macrophage ABCA1 and ABCG1, but not SR-BI, promote macrophage reverse cholesterol transport in vivo. J Clin Invest. 117, 2216–2224

6. Yvan-Charvet, L., Wang, N., and Tall, A. R. (2010) Role of HDL, ABCA1, and ABCG1 transporters in cholesterol efflux and immune responses. Arterioscler Thromb Vasc Biol. 30, 139–143

7. Smith, J. D., Le Goff, W., Settle, M., Brubaker, G., Waelde, C., Horwitz, A., and Oda, M. N. (2004) ABCA1 mediates concurrent cholesterol and phospholipid efflux to apolipoprotein A-I. J Lipid Res. 45, 635–644

8. Rothblat, G. H., and Phillips, M. C. (2010) High-density lipoprotein heterogeneity and function in reverse cholesterol transport. Curr Opin Lipidol. 21, 229–238

9. Brooks-Wilson, A., Marcil, M., Clee, S. M., Zhang, L.-H., Roomp, K., van Dam, M., Yu, L., Brewer, C., Collins, J. A., Molhuizen, H. O. F., Loubser, O., Ouelette, B. F. F., Fichter, K., Ashbourne-Excoffon, K. J. D., Sensen, C. W., Scherer, S., Mott, S., Denis, M., Martindale, D., Frohlich, J., Morgan, K., Koop, B., Pimstone, S., Kastelein, J. J. P., Genest, J., and Hayden, M. R. (1999) Mutations in ABC1 in Tangier disease and familial high-density lipoprotein deficiency. Nat Genet. 22, 336–345

10. Rust, S., Rosier, M., Funke, H., Real, J., Amoura, Z., Piette, J.-C., Deleuze, J.-F., Brewer, H. B., Duverger, N., Denèfle, P., and Assmann, G. (1999) Tangier disease is caused by mutations in the gene encoding ATP-binding cassette transporter 1. Nat Genet. 22, 352–355

11. Voight, B. F., Peloso, G. M., Orho-Melander, M., Frikke-Schmidt, R., Barbalic, M., Jensen, M. K., Hindy, G., Hólm, H., Ding, E. L., Johnson, T., Schunkert, H., Samani, N. J., Clarke, R., Hopewell, J. C., Thompson, J. F., Li, M., Thorleifsson, G., Newton-Cheh, C., Musunuru, K., Pirruccello, J. P., Saleheen, D., Chen, L., Stewart, A. F., Schillert, A., Thorsteinsdottir, U., Thorgeirsson, G., Anand, S., Engert, J. C., Morgan, T., Spertus, J., Stoll, M., Berger, K., Martinelli, N., Girelli, D., McKeown, P. P., Patterson, C. C., Epstein, S. E., Devaney, J., Burnett, M.-S., Mooser, V., Ripatti, S., Surakka, I., Nieminen, M. S., Sinisalo, J., Lokki, M.-L., Perola, M., Havulinna, A., de Faire, U., Gigante, B., Ingelsson, E., Zeller, T., Wild, P., de Bakker, P. I. W., Klungel, O. H., Maitland-van der Zee, A.-H., Peters, B. J. M., de Boer, A., Grobbee, D. E., Kamphuisen, P. W., Deneer, V. H. M., Elbers, C. C., Onland-Moret, N. C., Hofker, M. H., Wijmenga, C., Verschuren, W. M., Boer, J. M., van der Schouw, Y. T., Rasheed, A., Frossard, P., Demissie, S., Willer, C., Do, R., Ordovas, J. M., Abecasis, G. R., Boehnke, M., Mohlke, K. L., Daly, M. J., Guiducci, C., Burtt, N. P., Surti, A., Gonzalez, E., Purcell, S., Gabriel, S., Marrugat, J., Peden, J., Erdmann, J., Diemert, P., Willenborg, C., König, I. R., Fischer, M., Hengstenberg, C., Ziegler, A., Buysschaert, I., Lambrechts, D., Van de Werf, F., Fox, K. A., El Mokhtari, N. E., Rubin, D., Schrezenmeir, J., Schreiber, S., Schäfer, A., Danesh, J., Blankenberg, S., Roberts, R., McPherson, R., Watkins, H., Hall, A. S., Overvad, K., Rimm, E., Boerwinkle, E., Tybjaerg-Hansen, A., Cupples, L. A., Reilly, M. P., Melander, O., Mannucci, P. M., Ardissino, D., Siscovick, D., Elosua, R., Stefansson, K., O’Donnell, C. J., Salomaa, V., Rader, D. J., Peltonen, L., Schwartz, S. M., Altshuler, D., and Kathiresan, S. (2012) Plasma HDL cholesterol and risk of myocardial infarction: a Mendelian randomisation study. Lancet. 380, 572–580

12. Khera, A. V., Cuchel, M., de la Llera-Moya, M., Rodrigues, A., Burke, M. F., Jafri, K., French, B. C., Phillips, J. A., Mucksavage, M. L., Wilensky, R. L., Mohler, E. R., Rothblat, G. H., and Rader, D. J. (2011) Cholesterol efflux capacity, high-density lipoprotein function, and atherosclerosis. N Engl J Med. 364, 127–135

13. Rohatgi, A., Khera, A., Berry, J. D., Givens, E. G., Ayers, C. R., Wedin, K. E., Neeland, I. J., Yuhanna, I. S., Rader, D. R., de Lemos, J. A., and Shaul, P. W. (2014) HDL cholesterol efflux capacity and incident cardiovascular events. N Engl J Med. 371, 2383–2393

14. Peelman, F., Labeur, C., Vanloo, B., Roosbeek, S., Devaud, C., Duverger, N., Denèfle, P., Rosier, M., Vandekerckhove, J., and Rosseneu, M. (2003) Characterization of the ABCA transporter subfamily: identification of prokaryotic and eukaryotic members, phylogeny and topology. J Mol Biol. 325, 259–274

15. Qian, H., Zhao, X., Cao, P., Lei, J., Yan, N., and Gong, X. (2017) Structure of the human lipid exporter ABCA1. Cell. 169, 1228–1239

16. Sun, Y., and Li, X. (2022) Cholesterol efflux mechanism revealed by structural analysis of human ABCA1 conformational states. Nat Cardiovasc Res. 1, 238–245

17. Segrest, J. P., Tang, C., Song, H. D., Jones, M. K., Davidson, W. S., Aller, S. G., and Heinecke, J. W. (2022) ABCA1 is an extracellular phospholipid translocase. Nat Commun. 13, 4812

18. Sunidhi, S., Sacher, S., Atul, Garg, P., and Ray, A. (2022) Elucidating the structural features of ABCA1 in its heterogeneous membrane environment. Front Mol Biosci. 8, 803078

19. Plummer-Medeiros, A. M., Culbertson, A. T., Morales-Perez, C. L., and Liao, M. (2023) Activity and structural dynamics of human ABCA1 in a lipid membrane. J Mol Biol. 435, 168038

20. Kaur, A., Sacher, S., and Ray, A. (2026) Nucleotide-state-dependent cholesterol retention and flip-flop around human ABCA1 in coarse-grained simulations. Preprint at bioRxiv, 10.64898/2026.12.04.771398

21. [dataset] Kaur, A., Sacher, S., and Ray, A. (2026) Simulation data and analysis for: Nucleotide-State-Dependent Cholesterol Retention and Flip-Flop around Human ABCA1 in Coarse-Grained Simulations. Zenodo. 10.5281/zenodo.24304451

22. Segrest, J. P., Jones, M. K., Klon, A. E., Sheldahl, C. J., Hellinger, M., De Loof, H., and Harvey, S. C. (1999) A detailed molecular belt model for apolipoprotein A-I in discoidal high density lipoprotein. J Biol Chem. 274, 31755–31758

23. Ray, A., Ghosh, A., Chakraborty, R., Upadhyay, S. K., Maiti, S., Sengupta, S., and Thukral, L. (2018) Specific cholesterol binding drives drastic structural alterations in apolipoprotein A1. J Phys Chem Lett. 9, 6060–6065

24. Liu, M., Mei, X., Herscovitz, H., and Atkinson, D. (2019) N-terminal mutation of apoA-I and interaction with ABCA1 reveal mechanisms of nascent HDL biogenesis. J Lipid Res. 60, 44–57

25. Panagotopulos, S. E., Witting, S. R., Horace, E. M., Hui, D. Y., Maiorano, J. N., and Davidson, W. S. (2002) The role of apolipoprotein A-I helix 10 in apolipoprotein-mediated cholesterol efflux via the ATP-binding cassette transporter ABCA1. J Biol Chem. 277, 39477–39484

26. Chroni, A., Liu, T., Gorshkova, I., Kan, H.-Y., Uehara, Y., von Eckardstein, A., and Zannis, V. I. (2003) The central helices of ApoA-I can promote ATP-binding cassette transporter A1 (ABCA1)-mediated lipid efflux. J Biol Chem. 278, 6719–6730

27. Fitzgerald, M. L., Morris, A. L., Rhee, J. S., Andersson, L. P., Mendez, A. J., and Freeman, M. W. (2002) Naturally occurring mutations in the largest extracellular loops of ABCA1 can disrupt its direct interaction with apolipoprotein A-I. J Biol Chem. 277, 33178–33187

28. Kawanobe, T., Shiranaga, N., Kioka, N., Kimura, Y., and Ueda, K. (2019) Apolipoprotein A-I directly interacts with extracellular domain 1 of human ABCA1. Biosci Biotechnol Biochem. 83, 490–497

29. Nagao, K., Takahashi, K., Azuma, Y., Takada, M., Kimura, Y., Matsuo, M., Kioka, N., and Ueda, K. (2012) ATP hydrolysis-dependent conformational changes in the extracellular domain of ABCA1 are associated with apoA-I binding. J Lipid Res. 53, 126–136

30. Vedhachalam, C., Duong, P. T., Nickel, M., Nguyen, D., Dhanasekaran, P., Saito, H., Rothblat, G. H., Lund-Katz, S., and Phillips, M. C. (2007) Mechanism of ATP-binding cassette transporter A1-mediated cellular lipid efflux to apolipoprotein A-I and formation of high density lipoprotein particles. J Biol Chem. 282, 25123–25130

31. Phillips, M. C. (2018) Is ABCA1 a lipid transfer protein? J Lipid Res. 59, 749–763

32. Gulshan, K., Brubaker, G., Conger, H., Wang, S., Zhang, R., Hazen, S. L., and Smith, J. D. (2016) PI(4,5)P2 is translocated by ABCA1 to the cell surface where it mediates apolipoprotein A1 binding and nascent HDL assembly. Circ Res. 119, 827–838

33. Duong, P. T., Collins, H. L., Nickel, M., Lund-Katz, S., Rothblat, G. H., and Phillips, M. C. (2006) Characterization of nascent HDL particles and microparticles formed by ABCA1-mediated efflux of cellular lipids to apoA-I. J Lipid Res. 47, 832–843

34. Wassenaar, T. A., Ingólfsson, H. I., Böckmann, R. A., Tieleman, D. P., and Marrink, S. J. (2015) Computational lipidomics with insane. J Chem Theory Comput. 11, 2144–2155

35. Kroon, P. C., Grünewald, F., Barnoud, J., van Tilburg, M., Brasnett, C., Souza, P. C., Wassenaar, T. A., and Marrink, S. J. (2025) Martinize2 and Vermouth provide a unified framework for molecular topology generation. eLife. 12, RP90627

36. Marrink, S. J., Risselada, H. J., Yefimov, S., Tieleman, D. P., and de Vries, A. H. (2007) The Martini force field. J Phys Chem B. 111, 7812–7824

37. de Jong, D. H., Singh, G., Bennett, W. F. D., Arnarez, C., Wassenaar, T. A., Schäfer, L. V., Periole, X., Tieleman, D. P., and Marrink, S. J. (2013) Improved parameters for the Martini coarse-grained protein force field. J Chem Theory Comput. 9, 687–697

38. Bussi, G., Donadio, D., and Parrinello, M. (2007) Canonical sampling through velocity rescaling. J Chem Phys. 126, 014101

39. Teigen, M., Ølnes, Å. S., Bjune, K., Leren, T. P., Bogsrud, M. P., and Strøm, T. B. (2024) Functional characterization of missense variants affecting the extracellular domains of ABCA1 using a fluorescence-based assay. J Lipid Res. 65, 100482

40. Teigen, M., Ølnes, Å. S., Bjune, K., Bogsrud, M. P., and Strøm, T. B. (2025) Functional characterization of genetic variants affecting the intracellular domains of ATP-binding cassette transporter A1 (ABCA1). J Lipid Res. 66, 100854

41. Garg, P., Sacher, S., Mrinal, Atul, Gautam, P., and Ray, A. (2022) CICLOP: a robust and accurate computational framework for protein inner cavity detection. Bioinformatics. 38, 2153–2161

42. Michaud-Agrawal, N., Denning, E. J., Woolf, T. B., and Beckstein, O. (2011) MDAnalysis: a toolkit for the analysis of molecular dynamics simulations. J Comput Chem. 32, 2319–2327

43. Hassan, H. H., Denis, M., Lee, D.-Y. D., Iatan, I., Nyholt, D., Ruel, I., Krimbou, L., and Genest, J. (2007) Identification of an ABCA1-dependent phospholipid-rich plasma membrane apolipoprotein A-I binding site for nascent HDL formation: implications for current models of HDL biogenesis. J Lipid Res. 48, 2428–2442

44. Chambenoit, O., Hamon, Y., Marguet, D., Rigneault, H., Rosseneu, M., and Chimini, G. (2001) Specific docking of apolipoprotein A-I at the cell surface requires a functional ABCA1 transporter. J Biol Chem. 276, 9955–9960

45. Chroni, A., Liu, T., Fitzgerald, M. L., Freeman, M. W., and Zannis, V. I. (2004) Cross-linking and lipid efflux properties of apoA-I mutants suggest direct association between apoA-I helices and ABCA1. Biochemistry. 43, 2126–2139

46. Ishigami, M., Ogasawara, F., Nagao, K., Hashimoto, H., Kimura, Y., Kioka, N., and Ueda, K. (2018) Temporary sequestration of cholesterol and phosphatidylcholine within extracellular domains of ABCA1 during nascent HDL generation. Sci Rep. 8, 6170

47. Nagata, K. O., Nakada, C., Kasai, R. S., Kusumi, A., and Ueda, K. (2013) ABCA1 dimer-monomer interconversion during HDL generation revealed by single-molecule imaging. Proc Natl Acad Sci USA. 110, 5034–5039

48. Marrink, S. J., Monticelli, L., Melo, M. N., Alessandri, R., Tieleman, D. P., and Souza, P. C. T. (2023) Two decades of Martini: better beads, broader scope. WIREs Comput Mol Sci. 13, e1620

49. Pedersen, K. B., Ingólfsson, H. I., Ramirez-Echemendia, D. P., Borges-Araújo, L., Andreasen, M. D., Empereur-mot, C., Melcr, J., Ozturk, T. N., Bennett, W. F. D., Kjølbye, L. R., Brasnett, C., Corradi, V., Khan, H. M., Cino, E. A., Crowley, J., Kim, H., Fábián, B., Borges-Araújo, A. C., Pavan, G. M., Launay, G., Lolicato, F., Wassenaar, T. A., Melo, M. N., Thallmair, S., Carpenter, T. S., Monticelli, L., Tieleman, D. P., Schiøtt, B., Souza, P. C. T., and Marrink, S. J. (2025) The Martini 3 lipidome: expanded and refined parameters improve lipid phase behavior. ACS Cent Sci. 11, 1598–1610

50. Wang, Y., Zhang, Z., Arndt, J. E., Grisard, M., Song, C., Lin, Y., and Corry, B. (2026) Martini 3 overestimates lipid scrambling by membrane proteins. J Chem Theory Comput. 22, 11608–11616

51. Drajkowska, A., and Molski, A. (2026) Concentration effects in peptide–lipid bilayer interactions: a coarse-grained molecular dynamics study. J Phys Chem B. 130, 3332–3341

52. Javanainen, M., Martinez-Seara, H., and Vattulainen, I. (2017) Excessive aggregation of membrane proteins in the Martini model. PLoS ONE. 12, e0187936

53. Majumder, A., and Straub, J. E. (2021) Addressing the excessive aggregation of membrane proteins in the MARTINI model. J Chem Theory Comput. 17, 2513–2521

54. Lamprakis, C., Andreadelis, I., Manchester, J., Velez-Vega, C., Duca, J. S., and Cournia, Z. (2021) Evaluating the efficiency of the Martini force field to study protein dimerization in aqueous and membrane environments. J Chem Theory Comput. 17, 3088–3102

