## Supplementary_Data for "A membrane-coupled encounter state of lipid-free apolipoprotein A-I at the ABCA1 ectodomain"


#### Definitions

Contact rule throughout: two molecules are in contact in a frame when any pair of their beads is within 6 Å (0.6 nm). The exception is the membrane contact that classifies configurations (direct, ternary, membrane only) and the membrane distances quoted with them: these are to the phosphate (PO4) beads of the extracellular leaflet (Section 2.4). The analysis window is 0.5–5 µs unless stated. The three simulation systems S1, S2 and S3 differ in the starting position of ApoA1 (and in the positions of the lipids built around the proteins); each system was simulated in the ATP-unbound and the ATP-bound state with three replicate trajectories, so there are 18 trajectories, and a system in one state is written, for example, S1 ATP-unbound. The three replicates of a system and state share one starting structure and differ only in random seeds, so they are not independent starting conditions. Green: ATP-unbound; purple: ATP-bound.

#### Contents

| Item | Content | Cited in |
| --- | --- | --- |
| Supplemental Figure S1 | Simulated systems: composition, ABCA1 domains, ApoA1 domains and helices | Section 3.1 |
| Supplemental Figure S2 | Quality control per system: RMSD, radius of gyration, area per lipid, bilayer thickness | Section 3.1 |
| Supplemental Figure S3 | ABCA1 flexibility (B-factors) and principal motion in every run | Section 3.1 |
| Supplemental Figure S4 | ABCA1 architecture in the two states: NBD separation, TMD angle, ECD tilt, ECD–TMD distances and cavity volume | Section 3.1 |
| Supplemental Figure S5 | Chance contact, interaction energies, contact kinetics and pose | Sections 3.4, 3.5 |
| Supplemental Figure S6 | Consensus ABCA1 contact map | Sections 3.5, 4.2 |
| Supplemental Figure S7 | Published residues and contact: share contacted by functional class | Section 3.7 |
| Supplemental Figure S8 | Hotspot residues against conservation, ClinVar, gnomAD and mutagenesis | Section 3.7 |
| Supplemental Figure S9 | Lipid enrichment maps around ABCA1 and ApoA1 for every run | Section 3.9 |
| Supplemental Figure S10 | Lipid detail: domain-resolved lipid change with ATP, ApoA1 helix by lipid | Section 3.9 |
| Supplemental Movies S1, S2 | One run from each system, ATP-unbound and ATP-bound | Section 3.2 |
| Supplemental Tables S1–S6 | Quality control, controls and energetics, published residues and conservation, lipids, lipid-preferential residues, charged pairs (supplemental Tables S1 and S2 below; S3–S6 in the supplemental Excel file) | Sections 3.1, 3.4, 3.7–3.10, 4.2 |

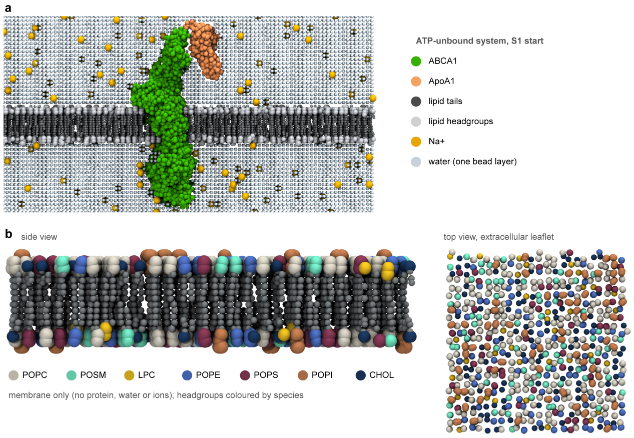



**c**

| | ATP-unbound | ATP-bound |
| --- | --- | --- |
| ABCA1 | residues 1–2305; 5,162 beads | residues 1–2270; 5,077 beads (incl. ATP) |
| ApoA1 | 243 residues; 542 beads | 243 residues; 542 beads |
| $Mg^{2+}$ | – | 2 |
| **Lipids (total)** | 8,343 | 8,346 |
| POPC | 3,005 | 3,006 |
| POSM | 1,001 | 1,001 |
| LPC | 417 | 417 |
| POPE | 1,001 | 1,001 |
| POPS | 667 | 667 |
| POPI | 834 | 835 |
| CHOL | 1,418 | 1,419 |
| Water beads | 412,503 (≈ 1.65 M waters) | 410,694 (≈ 1.64 M waters) |
| $Na^{+}$ (neutralising) | 1,532 | 1,530 |
| **Total beads** | 512,765 | 510,921 |
| Box (initial) | 50 × 50 × 25 nm | 50 × 50 × 25 nm |

Martini 2.2 protein (martinize2, elastic network 500 kJ $mol^{-1}$ $nm^{-2}$, 0.5–0.9 nm); Martini 2.0 lipids; non-polarisable water; no salt beyond neutralising $Na^{+}$. Both leaflets inserted as POPC:POSM:LPC:POPE:POPS:POPI:CHOL = 36:12:5:12:8:10:17.

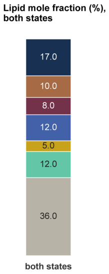



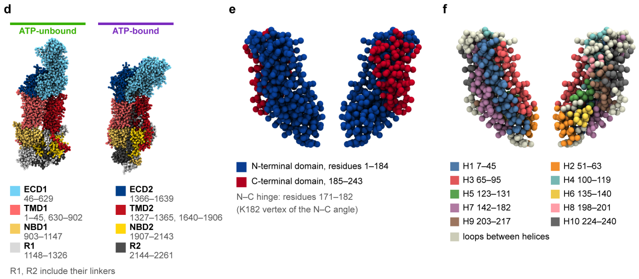



**Supplemental Figure S1. The simulated systems.** (a) Side view of the ATP-unbound starting system cut through ABCA1 (green), with ApoA1 (orange), lipids (grey; tails dark, headgroups light), $Na^{+}$ ions (gold) and one layer of water beads. (b) The membrane without protein, headgroups coloured by species: side view (left) and extracellular-leaflet top view (right). (c) Exact composition from the topology and coordinate files for both nucleotide states; the lipid mole fractions are identical in the two states and equal the INSANE target (POPC:POSM:LPC:POPE:POPS:POPI:CHOL = 36:12:5:12:8:10:17), shown as one bar. (d) ABCA1 domains in both states, shown upright with the extracellular domain up; the R1 and R2 colours include the adjacent linkers (R1 with linker 1148–1326; R2 with linker 2144–2261, with the non-native C-terminal residues of the simulated chain drawn in the same colour), whereas Section 2.1 restricts R1 to 1182–1251 and R2 to 2155–2220. (e) ApoA1 N-terminal domain (residues 1–184, blue) and C-terminal domain (185–243, red); the N–C angle of (23) uses L214–K182–R171. (f) ApoA1 helices H1–H10.

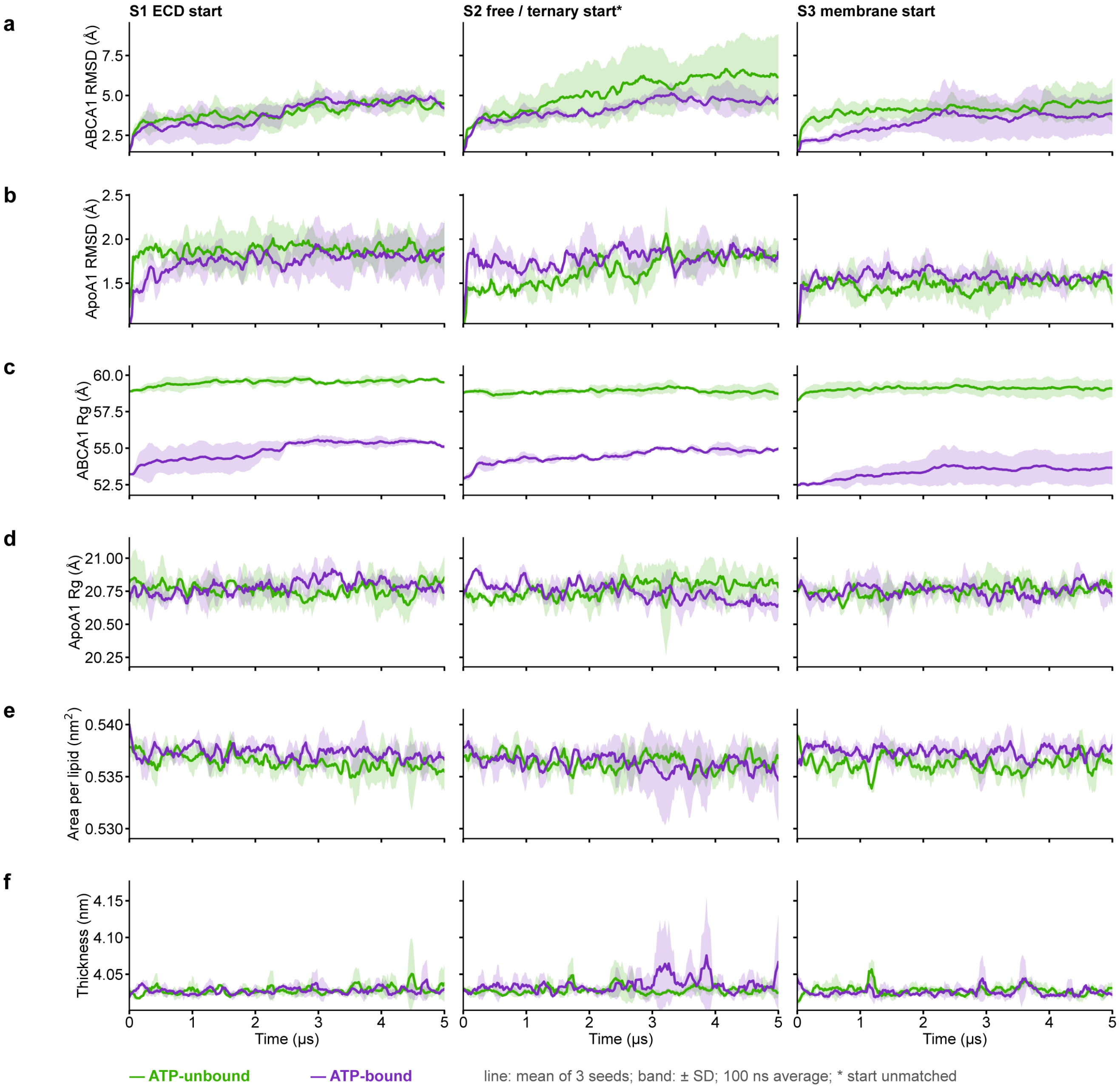



**Supplemental Figure S2. Simulation quality control, per system.** Columns are the three systems (S1, ECD start; S2, free start for ATP-unbound and ternary start for ATP-bound, so unmatched; S3, membrane start). Rows: (a, b) backbone-bead RMSD of ABCA1 and ApoA1 against the first frame after optimal fit; (c, d) radius of gyration; (e) box area per lipid (includes the protein footprint); (f) bilayer thickness. In each panel the green line is the mean of the three ATP-unbound seeds and the purple line the mean of the three ATP-bound seeds, with ± SD bands, after a 100 ns running average.

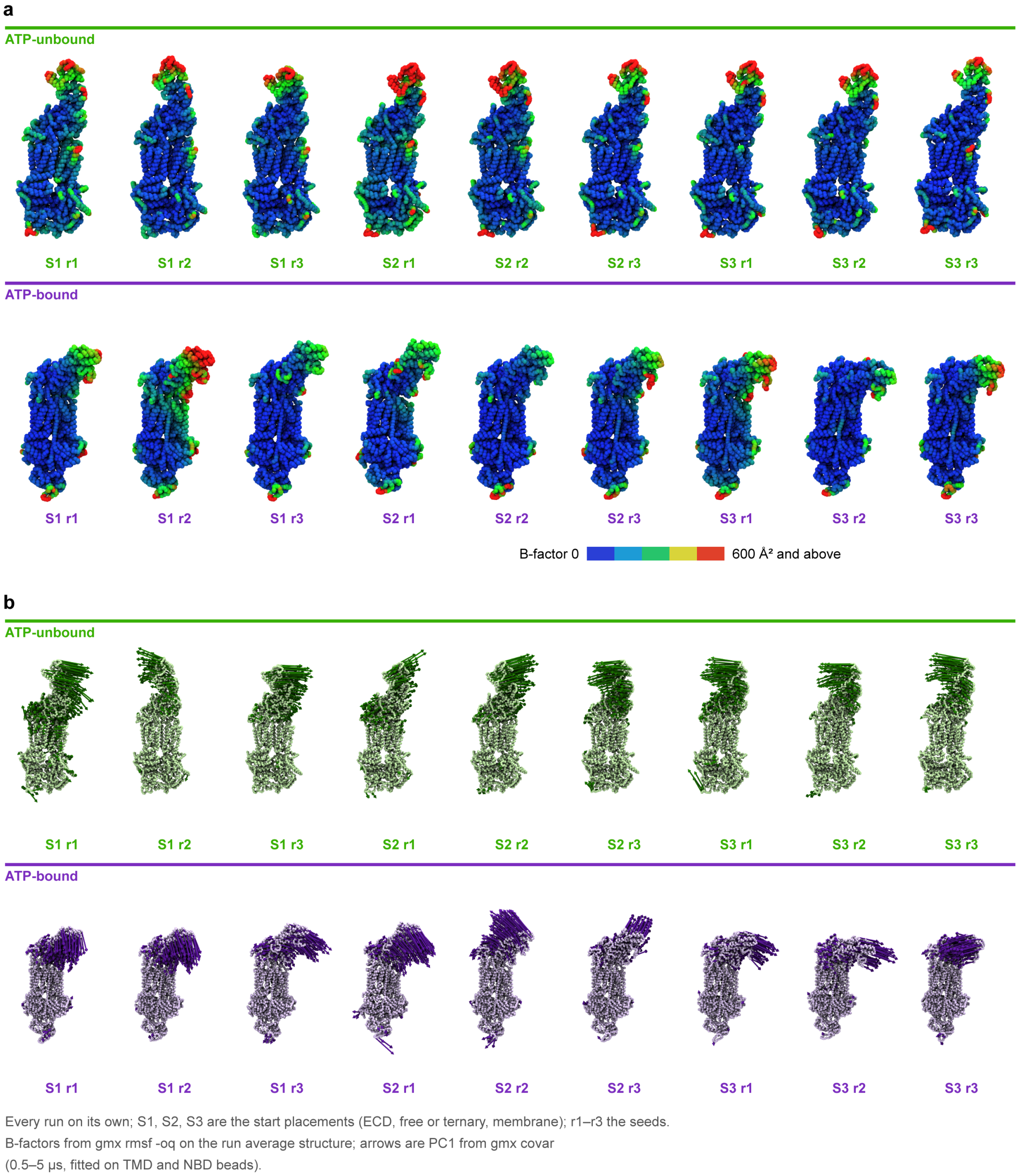


**Supplemental Figure S3. ABCA1 flexibility and principal motion in every run.** (a) Backbone B-factors from gmx rmsf -oq (fit and analysis on the backbone beads, 0.5–5 µs) drawn on the average structure of each of the 18 runs (top, nine ATP-unbound runs; bottom, nine ATP-bound runs; S1–S3 are the systems and r1–r3 the replicates); colour scale 0 to 600 $Å^2$ and above. (b) Porcupine plot of the first eigenvector from gmx covar (fit on the TMD and NBD backbone beads; analysis on all backbone beads; 0.5–5 µs, every 5 ns) for each run, written as an NMD file; spheres and arrows in the colour of the state, arrows for every third residue above a threshold. The PCA of a run describes the motion sampled in that run and is not a comparison of states. All structures are oriented with the TMD and NBD long axis vertical and TMD1 and TMD2 side by side.

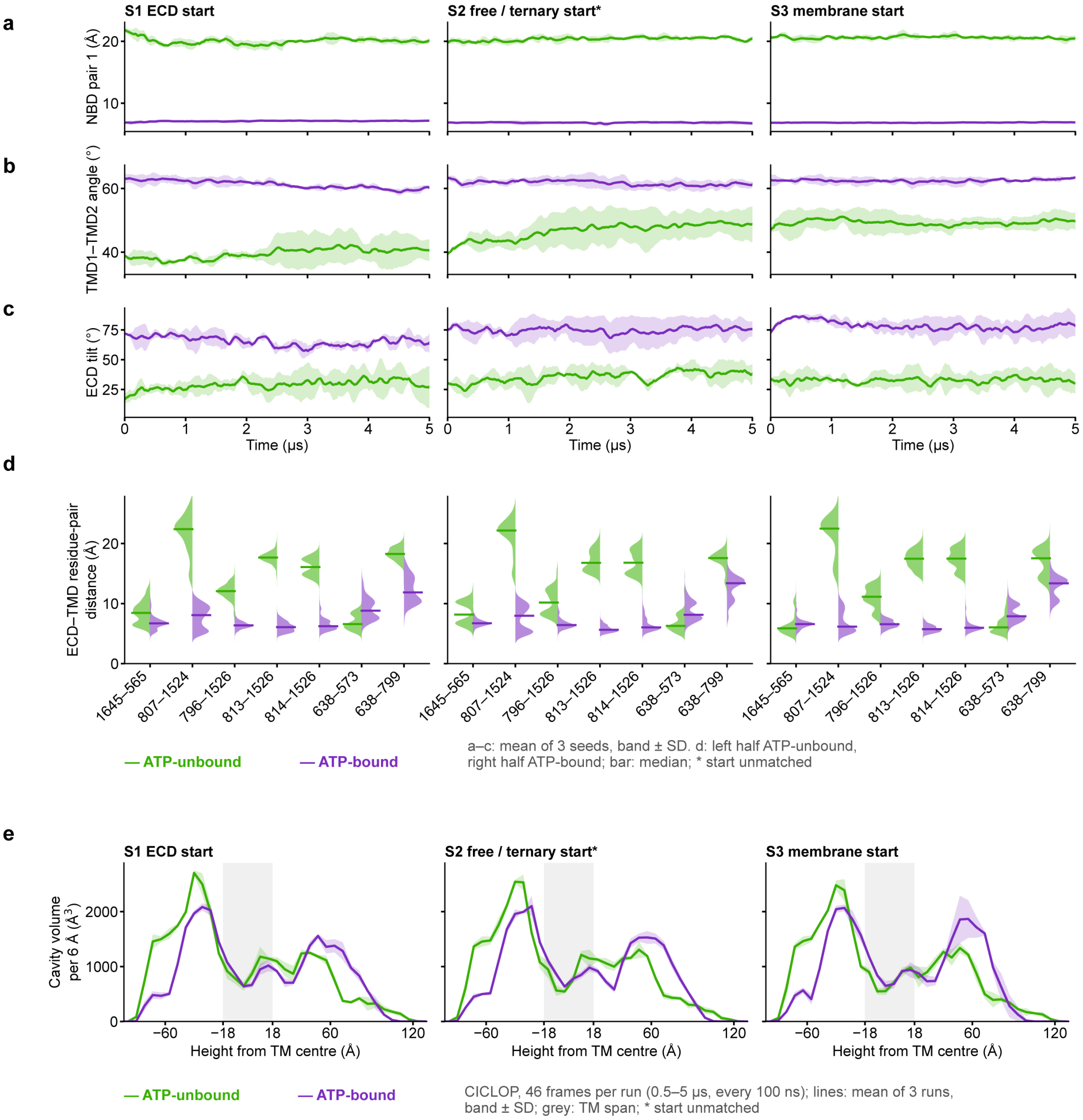



**Supplemental Figure S4. Architecture of ABCA1 in the two nucleotide states.** (a–c) Per system (columns: S1, ECD start; S2, free start for ATP-unbound and ternary start for ATP-bound, so unmatched; S3, membrane start): NBD pair-1 separation, TMD1–TMD2 angle, ECD tilt from the membrane normal against time; lines, mean of three seeds; bands, ± SD. (d) Distances between the seven ECD–TMD residue pairs used in the companion ABCA1-only study (1645–565, 807–1524, 796–1526, 813–1526, 814–1526, 638–573, 638–799; centres of mass of the residue beads), as split violins for ATP-unbound (left) and ATP-bound (right), 0.5–5 µs, three seeds pooled, bar = median. (e) Volume of the inner cavity by height from the centre of the transmembrane helices, positive towards the ECDs (CICLOP volume profile in 6 Å bins; 46 frames per run from 0.5 to 5 µs; line, mean of three seeds; band, ± SD between seeds; grey, ±18 Å around the centre). Green, ATP-unbound; purple, ATP-bound.

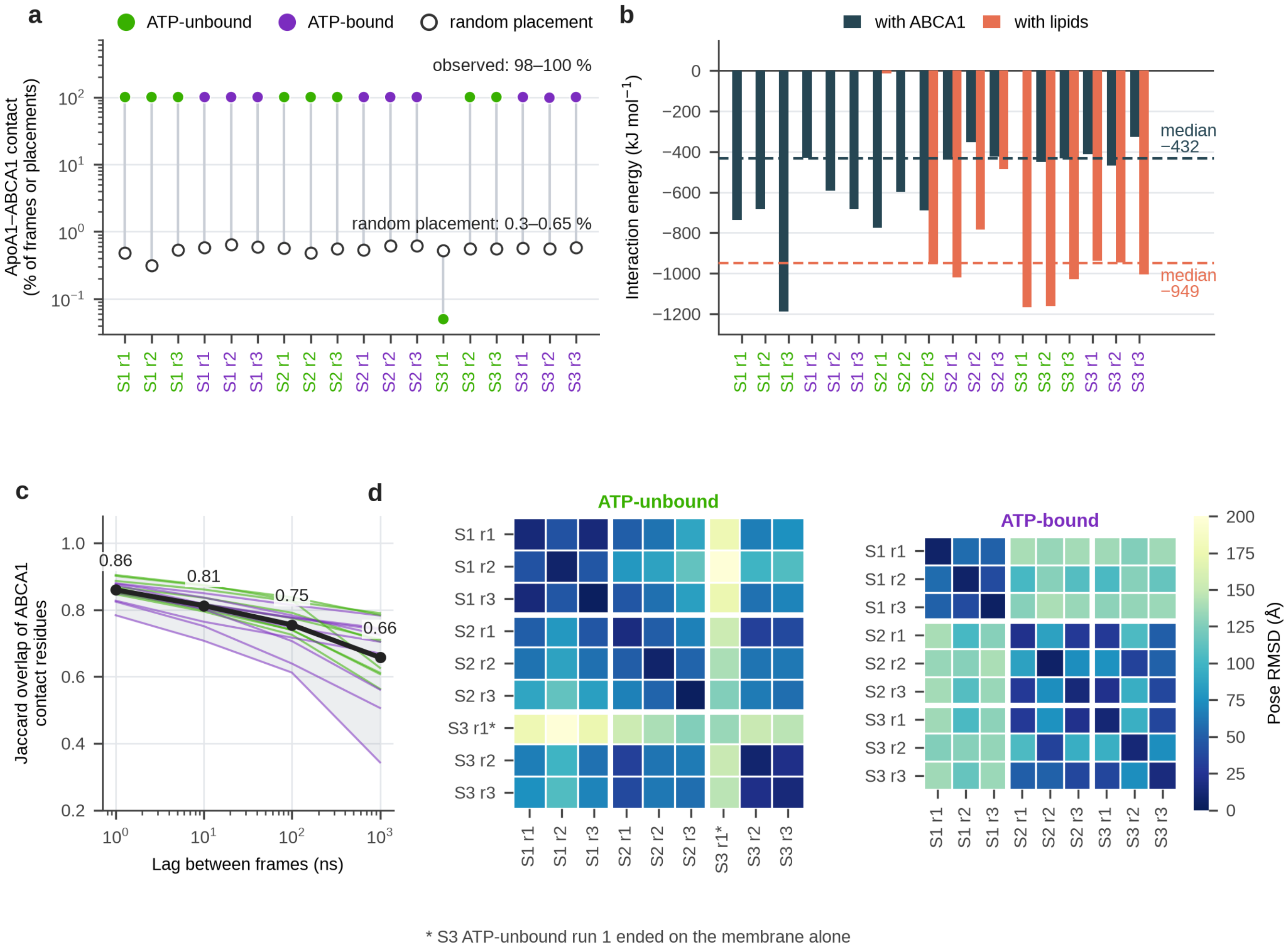


**Supplemental Figure S5. Controls, energetics and pose.** (a) Chance contact: fraction of frames with ApoA1–ABCA1 contact (filled) and probability of contact when ApoA1 is re-placed at random on the same membrane (open), per run, log axis; green, ATP-unbound; purple, ATP-bound. (b) Interaction energy of ApoA1 with ABCA1 and with lipids (Lennard-Jones plus Coulomb, kJ $mol^{-1}$) for the frames with that contact, per run; dashed lines, medians of the nine ternary runs; energies are interaction energies of the coarse-grained force field, not binding free energies. Run labels in a and b are coloured by nucleotide state. (c) Overlap (Jaccard index) of the ABCA1 residues in contact with ApoA1 in frames separated by 1 ns to 1 µs, per run (thin) and mean (thick). (d) Pose RMSD of ApoA1 between runs after superposition on the ABCA1 ectodomain (Å; mean over 91 frames per run), ATP-unbound (left) and ATP-bound (right); * S3 ATP-unbound run 1 ended on the membrane alone, with ApoA1 away from ABCA1. That run had no ApoA1–ABCA1 contact from 0.5 to 5 µs and is drawn at the floor of the axis in a; the observed range printed in a is that of the other 17 runs.

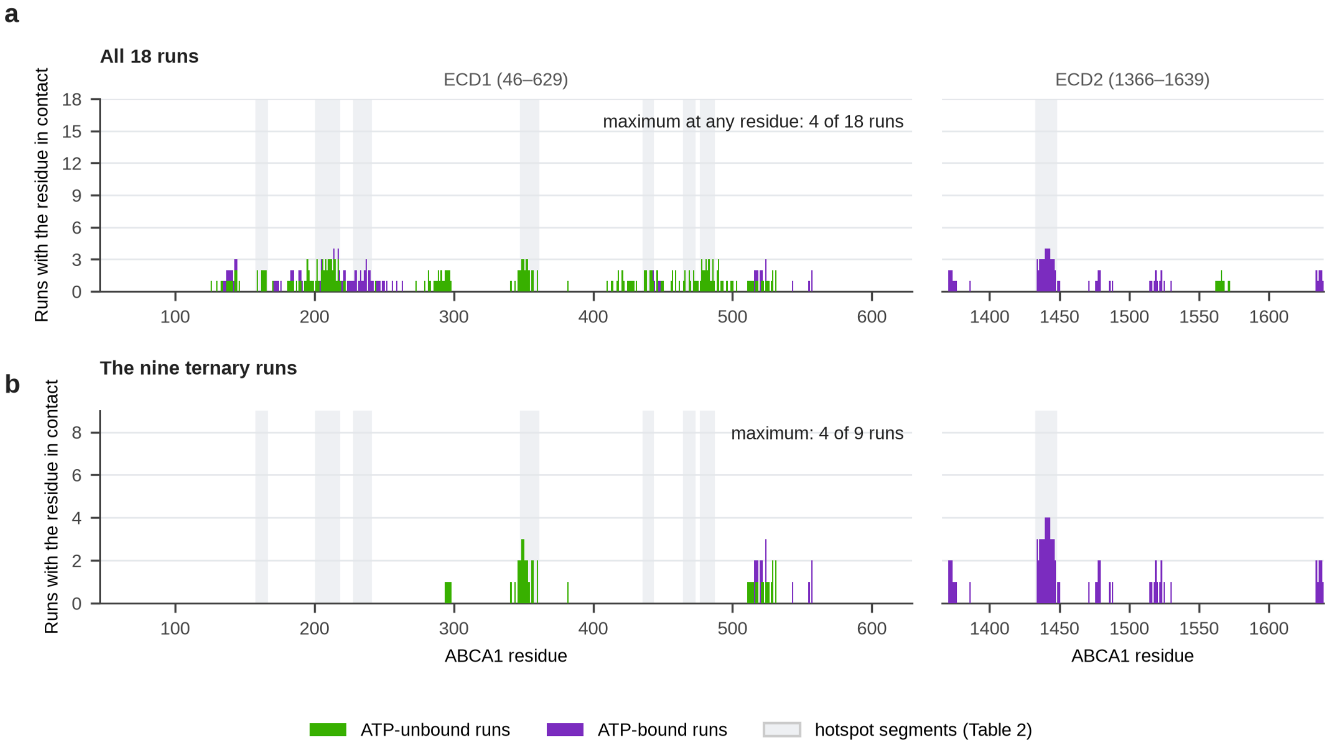



**Supplemental Figure S6. Consensus ABCA1 contact map.** Number of runs in which each residue of ECD1 (left) and ECD2 (right) was within 6 Å of any ApoA1 bead in at least 30% of the frames from 0.5 to 5 µs (1 ns stride), over (a) all 18 runs and (b) the nine ternary runs. Bar colour gives the nucleotide state of the runs (green, ATP-unbound; purple, ATP-bound); grey bands mark the eight hotspot segments (Table 2). No residue is in contact in more than four runs; contacted transmembrane residues outside the two ECDs (15 residues, at most two runs each) are not shown.

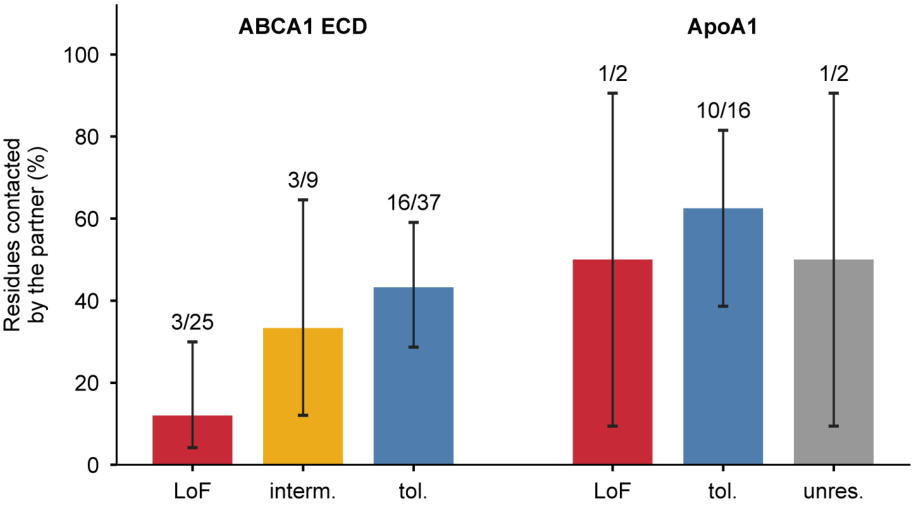


**Supplemental Figure S7. Published residues and contact.** Share of tested residues contacted in at least one trajectory, by functional class (loss of function, intermediate, tolerated; unresolved for ApoA1), with Wilson 95% intervals and counts; ABCA1 ECD1 and ECD2 together. Per-residue occupancies are in supplemental Table S3A and residue positions in Fig. 5a.

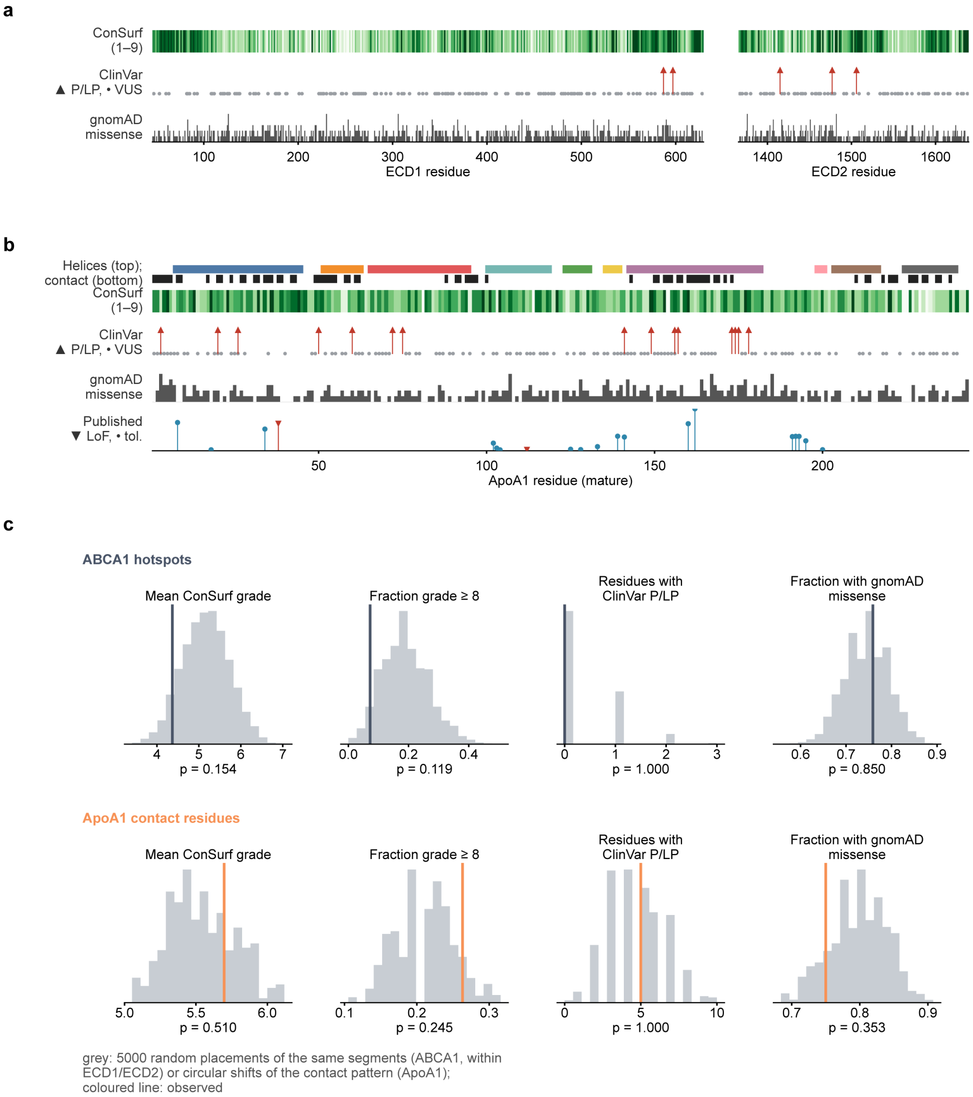


**Supplemental Figure S8. Hotspot residues against conservation, human variants and mutagenesis.** (a) ABCA1 ECD1 and ECD2 tracks: ConSurf grade (1, variable, to 9, conserved; mean of the ATP-unbound and ATP-bound models), ClinVar missense variants (red triangles, pathogenic or likely pathogenic; grey dots, uncertain significance), and gnomAD missense variants per residue (hotspot positions and published residues are shown in Fig. 5a). (b) The same tracks for ApoA1 (mature numbering), with helices H1–H10 and the residues in contact with ABCA1 (occupancy $\geq 0.30$ in at least two of three trajectories of a system and state) in the top row, and published loss-of-function (red triangles) or tolerated (blue dots) residues at their peak contact occupancy in the bottom row. (c) Observed value (coloured line) against 5,000 null draws (grey) for the mean ConSurf grade, the fraction of conserved residues (grade $\geq 8$), the number of residues with a ClinVar P/LP variant and the fraction of residues with a gnomAD missense variant; ABCA1, random placement of the eight segments within ECD1 and ECD2; ApoA1, circular shifts of the contact pattern; two-sided $P$. Per-segment values are in Table 2.

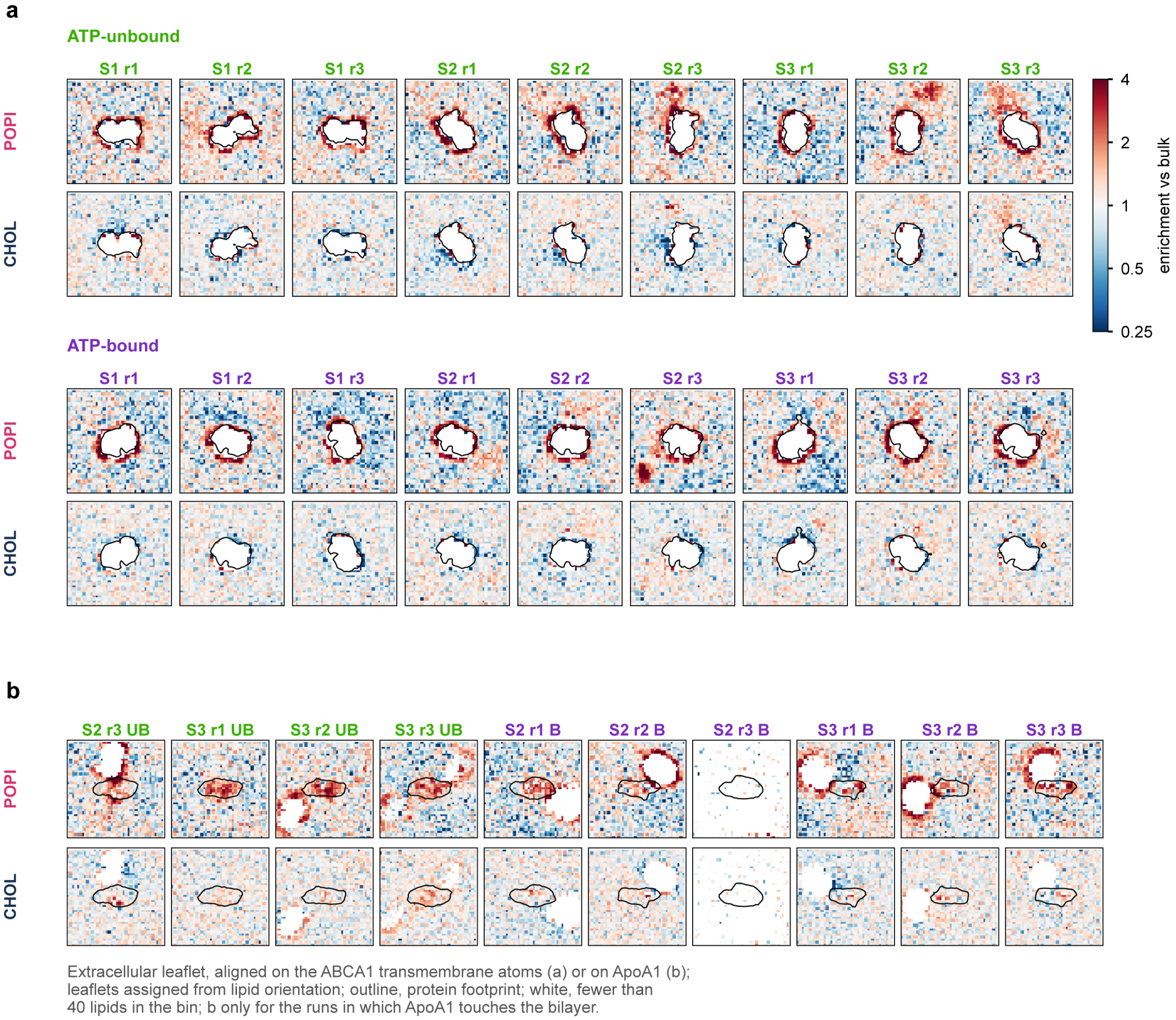


**Supplemental Figure S9. Lipid enrichment maps of every run.** (a) POPI and cholesterol enrichment (log2 of local fraction divided by bulk fraction) in the extracellular leaflet around ABCA1, aligned on the transmembrane atoms of ABCA1, for each of the 18 runs (nine ATP-unbound, nine ATP-bound; S1–S3 are the systems, r1–r3 the replicates); outline, protein footprint; white, fewer than 40 lipids in the bin. Leaflets were assigned lipid by lipid from the orientation of the PO4 bead relative to the tail beads (Section 2.8). (b) The same maps aligned on ApoA1 for the ten runs in which ApoA1 touches the bilayer; the map of S2 ATP-bound run 3 is sparse because ApoA1 touches the bilayer in only 106 of 226 sampled frames (this run switches between the direct and ternary configurations). Maps of single runs are noisy; the pooled versions are in Fig. 6a.

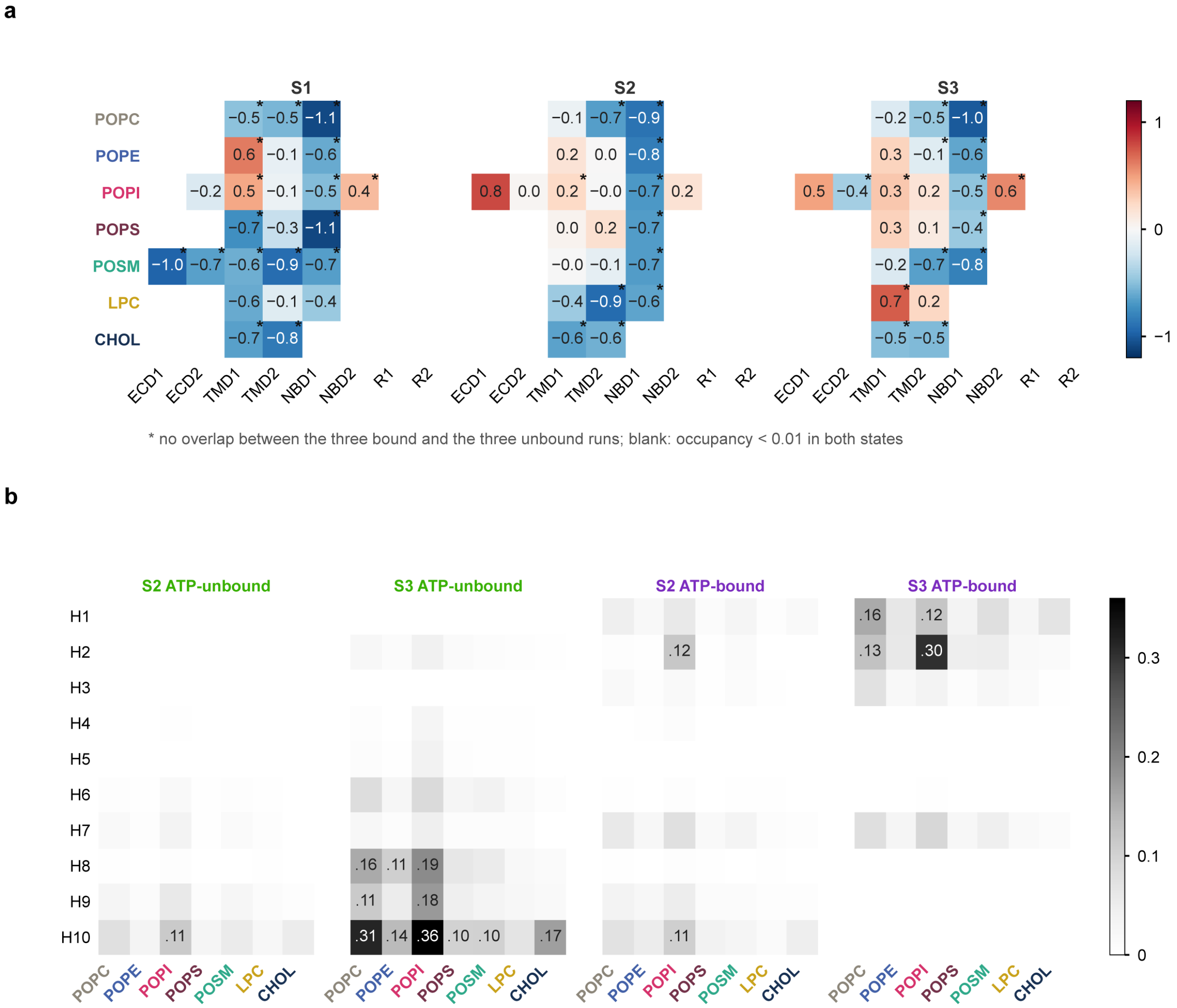


**Supplemental Figure S10. Lipid detail.** (a) Domain-resolved change in ABCA1 lipid occupancy, log2 (bound/unbound) per system; * no overlap between the three bound and three unbound runs; blank, occupancy < 0.01 in both states. S2 is not a matched comparison. (b) ApoA1 helix by lipid, mean occupancy of the runs of a system and state in frames with ApoA1 on the membrane; values ≥0.10 printed.

### Supplemental movies

**Supplemental Movie S1 (ATP-unbound).** One run from each system side by side (0–5 µs; 4 ns per frame to 0.6 µs, then 24 ns per frame): left panel, system S1, ECD start (run 1; stays direct); middle, system S2, free start (run 3; direct, then ternary); right, system S3, membrane start (run 1; ternary and membrane only). ABCA1 green, ApoA1 orange, lipids grey (tails dark, headgroups light); half of the bilayer shown, ApoA1 on the right; each frame is fitted to the transporter core in the membrane plane only, so the bilayer stays at its simulated orientation, and the core is tilted once so that its principal axis is upright. The label under each panel gives the configuration in that frame.

**Supplemental Movie S2 (ATP-bound).** The same layout for ATP-bound ABCA1 (purple): left panel, system S1, ECD start (run 2; stays direct); middle, system S2, ternary start (run 2; ternary with brief membrane-only and direct episodes); right, system S3, membrane start (run 1; ternary within 1 ns). The S2 ATP-bound panel starts from a ternary configuration and is not a matched comparison with the ATP-unbound middle panel.

Files: Supplemental_Movie_S1.mp4 and Supplemental_Movie_S2.mp4.

#### Supplemental tables

Supplemental Tables S1 and S2 are printed below; supplemental Tables S3–S6 are in the supplemental Excel file (one sheet each, with blocks A–D), which also holds the start distances of Table 1 and the hotspot values of Table 2:

- Supplemental Table S1. Simulation quality control per trajectory (below).
- Supplemental Table S2. Controls and energetics: A, per run (first contact, chance contact, interaction energies); B, per hotspot segment (contact duration, interaction energy); C, bead pairs and energy per bead pair (below).
- Supplemental Table S3. Published residues and conservation: A, ABCA1 ECD and ApoA1 residues with functional class and per-system occupancy; B, conservation, ClinVar and gnomAD tests of the hotspot and ApoA1 contact residues against null placements.
- Supplemental Table S4. Charged-bead contacts at the ApoA1 interface: A, charge complementarity per run; B, persistent charged pairs.
- Supplemental Table S5. Lipids: A, lipid classes by protein contact in the ten runs in which ApoA1 touches the bilayer; B, ABCA1 lipid contact index per trajectory (ProLint-style).
- Supplemental Table S6. Lipid-preferential ABCA1 residues: A, counts per lipid, system and state; B, residue types of the transmembrane residues; C, tests against published functional residues and conservation; D, annotated residue list.

#### Supplemental Table S1. Simulation quality control per trajectory (0.5–5 μs means).

| Run | ABCA1 RMSD, mean 0.5–5 μs (Å) | ABCA1 RMSD, final (Å) | ApoA1 RMSD, mean (Å) | ABCA1 Rg, mean (Å) | ApoA1 Rg, mean (Å) | Box area per lipid ($nm^2$) | Bilayer thickness PO4-PO4 (nm) | PC1 share of backbone variance, gmx covar (%) |
|---|---|---|---|---|---|---|---|---|
| S1 ATP-unbound r1 | 3.74 | 3.94 | 1.97 | 59.57 | 20.71 | 0.5358 | 4.033 | 52.5 |
| S1 ATP-unbound r2 | 3.77 | 4.35 | 1.68 | 59.55 | 20.82 | 0.5363 | 4.028 | 33.9 |
| S1 ATP-unbound r3 | 4.69 | 5.07 | 1.98 | 59.55 | 20.76 | 0.5369 | 4.025 | 59.1 |
| S1 ATP-bound r1 | 3.54 | 3.15 | 1.64 | 54.70 | 20.76 | 0.5374 | 4.026 | 56.2 |
| S1 ATP-bound r2 | 4.00 | 4.25 | 1.68 | 54.75 | 20.80 | 0.5370 | 4.030 | 80.3 |
| S1 ATP-bound r3 | 4.52 | 4.29 | 2.01 | 55.48 | 20.81 | 0.5373 | 4.027 | 27.7 |
| S2 ATP-unbound r1 | 7.07 | 9.18 | 1.58 | 58.60 | 20.71 | 0.5361 | 4.032 | 62.7 |
| S2 ATP-unbound r2 | 3.79 | 3.71 | 1.71 | 59.05 | 20.82 | 0.5365 | 4.027 | 58.1 |
| S2 ATP-unbound r3 | 5.34 | 4.94 | 1.72 | 59.08 | 20.78 | 0.5365 | 4.027 | 45.1 |
| S2 ATP-bound r1 | 4.53 | 4.50 | 1.79 | 54.65 | 20.72 | 0.5370 | 4.031 | 69.5 |
| S2 ATP-bound r2 | 3.90 | 4.27 | 1.84 | 54.53 | 20.71 | 0.5371 | 4.028 | 25.2 |
| S2 ATP-bound r3 | 4.48 | 5.48 | 1.73 | 54.58 | 20.78 | 0.5347 | 4.048 | 51.4 |
| S3 ATP-unbound r1 | 4.43 | 4.63 | 1.61 | 59.56 | 20.79 | 0.5360 | 4.028 | 38.0 |
| S3 ATP-unbound r2 | 4.67 | 6.37 | 1.45 | 58.56 | 20.74 | 0.5361 | 4.029 | 51.1 |
| S3 ATP-unbound r3 | 3.50 | 3.07 | 1.38 | 59.20 | 20.73 | 0.5364 | 4.028 | 39.3 |
| S3 ATP-bound r1 | 4.66 | 5.54 | 1.53 | 54.35 | 20.78 | 0.5372 | 4.026 | 63.7 |
| S3 ATP-bound r2 | 2.64 | 2.81 | 1.62 | 52.48 | 20.75 | 0.5376 | 4.025 | 32.3 |
| S3 ATP-bound r3 | 3.03 | 3.67 | 1.59 | 53.53 | 20.73 | 0.5372 | 4.028 | 44.4 |

**Supplemental Table S2A. Controls and energetics per run.** First ABCA1 contact is the first frame (1 ns sampling) with any ApoA1–ABCA1 bead pair within 6 Å; contact and chance contact are described in Section 2.10 (contact is the share of the 91 frames at 50 ns spacing from 0.5 to 5 µs, so it can differ slightly from Table 1, which uses every 1 ns frame; S3 ATP-bound run 2: 97.8% here, 98.6% in Table 1) and energies in Section 2.11 (kJ $mol^{-1}$, Lennard-Jones plus Coulomb, mean over frames with that contact at 5 ns spacing, lipid contact meaning any lipid bead within 6 Å; a dash marks fewer than 20 frames). S3 ATP-unbound run 1 first touched ABCA1 at 0.014 µs and not after 0.5 µs, hence 0.0% in the analysis window.

| Run | First ABCA1 contact (µs) | ApoA1–ABCA1 contact, % of frames | Chance contact, % of placements | ApoA1–ABCA1 energy (kJ $mol^{-1}$) | ApoA1–lipid energy (kJ $mol^{-1}$) | Coulomb share of ABCA1 energy (%) |
| --- | --- | --- | --- | --- | --- | --- |
| S1 ATP-unbound r1 | <0.001 | 100.0 | 0.48 | -737 | - | 1 |
| S1 ATP-unbound r2 | <0.001 | 100.0 | 0.31 | -685 | - | 2 |
| S1 ATP-unbound r3 | <0.001 | 100.0 | 0.54 | -1190 | - | 1 |
| S1 ATP-bound r1 | <0.001 | 100.0 | 0.58 | -430 | - | 5 |
| S1 ATP-bound r2 | <0.001 | 100.0 | 0.65 | -593 | - | 2 |
| S1 ATP-bound r3 | <0.001 | 100.0 | 0.60 | -685 | - | 3 |
| S2 ATP-unbound r1 | 0.041 | 100.0 | 0.57 | -774 | -15 | 2 |
| S2 ATP-unbound r2 | 0.078 | 100.0 | 0.49 | -597 | - | 3 |
| S2 ATP-unbound r3 | 0.002 | 100.0 | 0.55 | -690 | -949 | 3 |
| S2 ATP-bound r1 | <0.001 | 100.0 | 0.53 | -433 | -1020 | 3 |
| S2 ATP-bound r2 | <0.001 | 100.0 | 0.62 | -352 | -785 | 3 |
| S2 ATP-bound r3 | <0.001 | 100.0 | 0.62 | -423 | -485 | 1 |
| S3 ATP-unbound r1 | 0.014 | 0.0 | 0.53 | - | -1167 | - |
| S3 ATP-unbound r2 | 0.019 | 100.0 | 0.56 | -452 | -1162 | 1 |
| S3 ATP-unbound r3 | 0.296 | 100.0 | 0.56 | -432 | -1030 | 3 |
| S3 ATP-bound r1 | 0.001 | 100.0 | 0.57 | -412 | -937 | 1 |
| S3 ATP-bound r2 | 0.001 | 97.8 | 0.56 | -469 | -948 | 2 |
| S3 ATP-bound r3 | 0.001 | 100.0 | 0.58 | -328 | -1005 | 4 |

**Supplemental Table S2B. Hotspot segments.** Runs with occupancy $\geq 0.30$ among the 18 runs; bout length (in frames at 1 ns spacing; 4,501 is the whole window) and energy are means over those runs.

| Segment | Runs with occupancy $\geq 0.30$ (of 18) | Mean occupancy in those runs | Mean uninterrupted contact bout, gaps $\leq 5$ ns closed (frames at 1 ns spacing) | Interaction energy with ApoA1 while in contact (kJ $mol^{-1}$) |
| --- | --- | --- | --- | --- |
| 159–165 | 2 | 0.93 | 4218 | -74 |
| 202–217 | 5 | 0.99 | 3821 | -171 |
| 229–240 | 3 | 1.00 | 4501 | -161 |
| 349–360 | 4 | 0.99 | 3655 | -171 |
| 437–442 | 2 | 0.92 | 4176 | -45 |
| 466–472 | 2 | 0.93 | 4178 | -83 |
| 478–486 | 3 | 0.90 | 2185 | -150 |
| 1434–1447 | 4 | 1.00 | 4501 | -283 |

**Supplemental Table S2C. Bead pairs and energy per bead pair.** Bead pairs between ApoA1 and ABCA1 or lipid within 6 Å, averaged over the frames with that contact (5 ns spacing), and the mean energy divided by the mean number of pairs (a dash marks fewer than 20 frames; Section 2.11). S2 ATP-unbound run 1 is a direct run (Table 1) with a lipid bead within 6 Å in 36 of 901 frames and 2 bead pairs on average; its lipid value is not part of the per-pair statistics of Section 3.4.

| Run | ApoA1–ABCA1 bead pairs ≤ 6 Å | Energy per ApoA1–ABCA1 bead pair (kJ $mol^{-1}$) | ApoA1–lipid bead pairs ≤ 6 Å | Energy per ApoA1–lipid bead pair (kJ $mol^{-1}$) |
| --- | --- | --- | --- | --- |
| S1 ATP-unbound r1 | 121 | -6.1 | - | - |
| S1 ATP-unbound r2 | 118 | -5.8 | - | - |
| S1 ATP-unbound r3 | 195 | -6.1 | - | - |
| S1 ATP-bound r1 | 65 | -6.6 | - | - |
| S1 ATP-bound r2 | 101 | -5.9 | - | - |
| S1 ATP-bound r3 | 116 | -5.9 | - | - |
| S2 ATP-unbound r1 | 120 | -6.4 | 2 | -8.4 |
| S2 ATP-unbound r2 | 93 | -6.4 | - | - |
| S2 ATP-unbound r3 | 118 | -5.9 | 154 | -6.2 |
| S2 ATP-bound r1 | 71 | -6.1 | 163 | -6.3 |
| S2 ATP-bound r2 | 54 | -6.5 | 124 | -6.4 |
| S2 ATP-bound r3 | 71 | -5.9 | 78 | -6.2 |
| S3 ATP-unbound r1 | - | - | 184 | -6.3 |
| S3 ATP-unbound r2 | 70 | -6.4 | 182 | -6.4 |
| S3 ATP-unbound r3 | 64 | -6.8 | 167 | -6.2 |
| S3 ATP-bound r1 | 72 | -5.7 | 150 | -6.2 |
| S3 ATP-bound r2 | 72 | -6.5 | 152 | -6.2 |
| S3 ATP-bound r3 | 53 | -6.2 | 160 | -6.3 |

### Supplemental references


23. Ray, A., Ghosh, A., Chakraborty, R., Upadhyay, S. K., Maiti, S., Sengupta, S., and Thukral, L. (2018) Specific cholesterol binding drives drastic structural alterations in apolipoprotein A1. J Phys Chem Lett. 9, 6060-6065
